# Basement membrane dynamics govern salivary gland budding morphogenesis

**DOI:** 10.64898/2026.12.09.772439

**Authors:** Justin Tauber, E. Angelo Morales, Hangyu Li, Jijun Cui, Carsen Stringer, Gary P. T. Choi, Shaohe Wang, L. Mahadevan

**Affiliations:** School of Engineering and Applied Sciences, Harvard University, Cambridge, MA 02138, USA; Janelia Research Campus, Howard Hughes Medical Institute, Ashburn, VA 20147, USA; Department of Mathematics, The Chinese University of Hong Kong, Hong Kong; Department of Organismic and Evolutionary Biology, Harvard University, Cambridge, MA 02138, USA; Department of Physics, Harvard University, Cambridge, MA 02138, USA

**Keywords:** Branching morphogenesis, Budding morphogenesis, Basement membrane, Salivary gland

## Abstract

Many mammalian organs form branched structures by repeatedly splitting growing epithelial buds, creating large surfaces for secretion and exchange. Yet how the basement membrane, a thin extracellular sheet surrounding the epithelium, controls bud formation and shape remains unclear. Here, we use three-dimensional live imaging of the basement membrane and quantitative shape analysis to track bud and cleft formation in embryonic mouse salivary glands. Most cell-scale membrane deformations are transient, but some consolidate into clefts. We develop a minimal two-dimensional model in which budding emerges as a dynamic mechanical instability: epithelial growth loads the basement membrane faster than it can relax through changes in shape. The model predicts that increasing effective membrane thickness suppresses budding, whereas subsequent thinning accelerates shape change. To test these predictions in cultured glands, we inhibited matrix-degrading enzymes, which increased collagen IV signal, a proxy for basement membrane thickness, and suppressed budding in a dose-dependent manner. After inhibitor removal, glands showed a greater relative increase in bud number than vehicle-treated controls, qualitatively consistent with our model predictions. Together, our findings provide a physical framework for understanding how basement membrane dynamics couple tissue growth to self-organized changes in organ shape.

## Introduction

Morphogenesis combines genetic programs with physical self-organization to shape living matter ^1^. A hallmark of active self-organizing processes is that shape can evolve from local rules for both sensing and action, without a direct program that encodes target morphology. Instead, initial and boundary conditions combined with how active tissue grows and remodels along with its mechanical properties guide morphogenesis toward forms adapted for function ^2^. Understanding how such self-organized processes are controlled will deepen our understanding of natural development and likely inspire innovations in tissue engineering.

Branching morphogenesis in organs such as the mammary and salivary glands exemplifies how local rules generate complex architectures ^3–6^. Theory shows that key features of branching can emerge from simple local rules guided by external cues ^3,4,7,8^. In this view, local rules for tip splitting, elongation, and termination interact with external cues for global guidance ^7^. What remains unclear is how such rules arise from cell-level interactions ^9^, a link that would enable targeted perturbation for both scientific understanding and tissue engineering.

### Branching morphogenesis of the salivary gland

We use the mouse embryonic salivary gland because its small size enables live whole-organ imaging at cellular resolution ^10^. Branching begins around embryonic day 12 (E12; Fig. 1A) ^11^. At this stage, a cluster of densely packed epithelial cells is surrounded by loosely packed mesenchymal cells, separated by the basement membrane (BM), a thin extracellular matrix (ECM) layer composed primarily of collagen IV and laminin ^12^ (Fig. 1B). The BM separates these epithelial and mesenchymal compartments.

**Figure 1.**
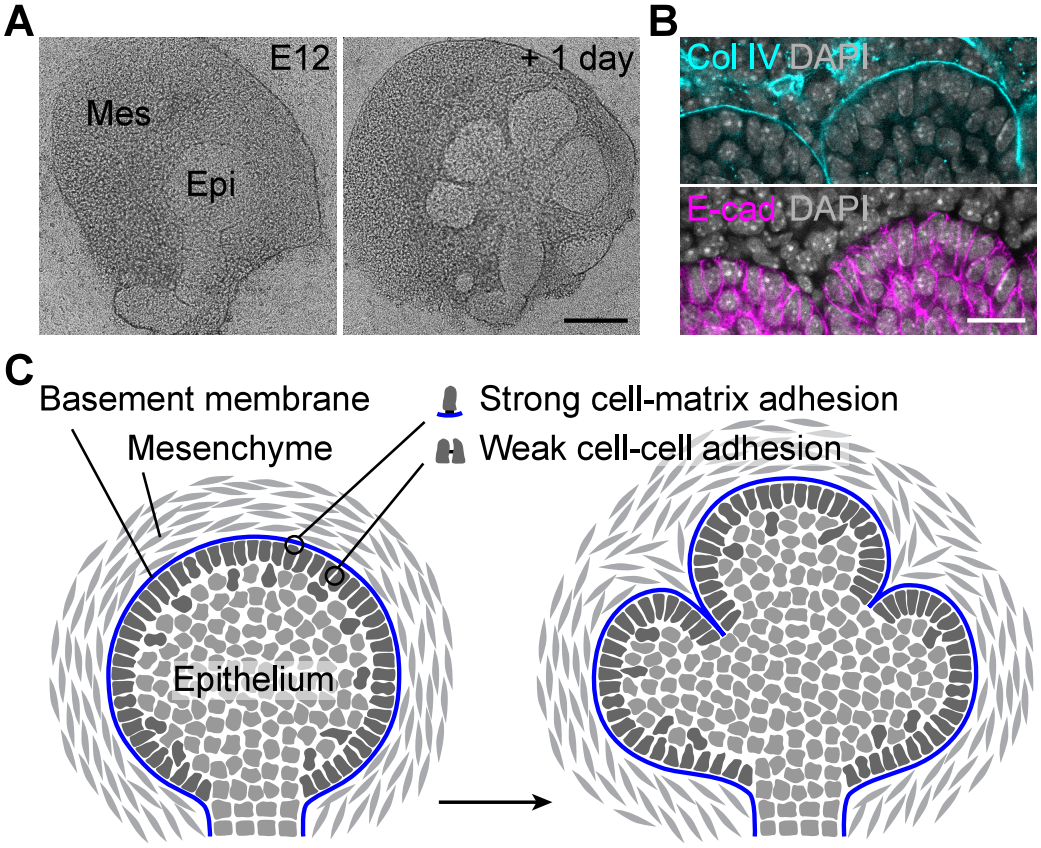
Budding morphogenesis of the mouse salivary gland. (A) Phase-contrast images of an E12 mouse salivary gland at isolation and after one day of *ex vivo* culture. Mes, mesenchyme; Epi, epithelium. (*B*) Confocal images of an E13 salivary gland showing collagen IV (basement membrane; cyan, upper panel) and E-cadherin (epithelial cells; magenta, lower panel), with DAPI-stained nuclei in gray. (*C*) Schematic of the epithelial and extracellular organization before and during budding. The basement membrane (blue) separates the dense epithelium from the surrounding mesenchyme. Outer epithelial cells (dark gray) have strong cell–matrix and weak cell–cell adhesion, whereas inner cells (light gray) have strong cell–cell and weak cell–matrix adhesion. The schematic illustrates a framework in which differential epithelial growth and adhesion contribute to budding ^10^. Scale bars: 200 *µ*m (A); 20 *µ*m (B).

During development, a single epithelial bud becomes a highly arborized structure through repeated rounds of bud splitting and ductal extension (Fig. 1C). Bud splitting is driven by differential growth and adhesion between outer and inner epithelial cells ^10^. Faster growth in the outer layer creates a surplus of cell mass at the surface; strong cell-matrix adhesion promotes spreading along the BM, whereas weaker cell-cell adhesion facilitates rearrangements. A similar arrangement operates in the stratified pancreatic bud: outer cells contacting the BM rearrange frequently, and integrin signaling lowers their cell-cell adhesion, which is required to initiate branching ^13,14^. Splitting is characterized by the formation of a few sharp inward clefts (Fig. 1C), yet the determinants of cleft number and geometry remain unknown. We therefore ask how local rules for tip splitting emerge from physical interactions.

### Role of basement membrane mechanics

The BM shapes many epithelial tissues ^15–18^ and plays a pivotal mechanical role in salivary gland branching ^11^. Strong cell-matrix adhesion biases outer epithelial cells to re-establish contact with the BM by re-inserting into the surface layer after transient mitotic extrusion, thereby creating pressure for surface expansion ^10^. However, this expansion is constrained by the BM’s limited stretchability. To locally modulate BM mechanics, cells secrete ECM proteases (MMPs, ADAMs, and ADAMTSs) while simultaneously producing new BM components to preserve integrity ^19^. This dynamic balance generates microperforations that allow the BM to deform around motile epithelial cells, resembling fish trapped in a net ^20^. Perturbing this balance, either by inhibiting protease activity or by adding excessive recombinant collagenase, abolishes branching ^10,20^, underscoring the essential role of BM remodeling in morphogenesis.

Despite this central role, the mechanical principles by which the BM regulates early budding remain poorly understood. Specifically, how the interplay between epithelial growth, BM deformation, and time-dependent remodeling yields stable yet adaptable morphologies is unclear. To address this, we combine quantitative live imaging with a minimal theoretical framework to probe mechanical coupling within the BM-epithelium system at budding onset. This strategy links measurable remodeling dynamics to local rules that drive self-organized shape change.

## Results

### Tracking basement membrane morphodynamics

We combined experimental and computational strategies to track basement membrane (BM) morphodynamics during salivary gland branching. To fluorescently label the BM, we used a knock-in mouse in which mNeonGreen (mNG) is fused to the C-terminus of the *α*2 subunit of type IV collagen at the endogenous *Col4a2* locus. The COL4A2-mNG fusion localized to BMs throughout the developing salivary gland, including those surrounding epithelial cells and the vascular endothelium (Fig. S1A). To distinguish epithelial from vascular BMs, we used peanut agglutinin (PNA), a lectin that binds *Drosophila* laminin ^21^. In the developing salivary gland, PNA labeled the epithelial BM and the epithelial cell surface (Fig. S1A). The combined COL4A2-mNG and PNA signals therefore helped distinguish epithelial from vascular BMs.

To track BM dynamics over time, we performed time-lapse volumetric (4D) two-photon imaging of *ex vivo* cultured salivary glands isolated from E12–E13 mouse embryos. During live imaging, glands were cultured under mild confinement between a coverglass and a polycarbonate filter, approximating their *in vivo* environment between the tongue and mandible (see Methods and ^10^). We define the whole-gland *xy* plane as parallel to these mounting surfaces, with the *z* axis perpendicular to them. To preserve viability during long-term imaging, excitation power was minimized, producing dim and noisy raw image volumes, particularly at actively branching sites where BMs are thinnest. To address this, we trained a denoising model based on three-dimensional residual channel attention networks (3D-RCAN) on paired volumes with low and high signal-to-noise ratios (SNR) ^22^, improving the visibility of BM structures in noisy images (Fig. S1B).

To segment the 3D epithelial volume from denoised BM images, we fine-tuned Cellpose-SAM ^23,24^. Draft segmentations generated using a workflow adapted from RACE ^25^ were manually curated to provide reference annotations (see *Methods*). A benchmark model trained on 15 annotated volumes achieved a mean foreground-normalized voxel error of 2.76% and a mean intersection-over-union (IoU) of 0.9729 in five held-out volumes (Fig. S1C–D). These held-out volumes were time points from glands represented in training. A separate production model was trained using the full annotation set and additional manually annotated sections, then applied to the 4D image series.

Time-resolved 3D segmentations revealed numerous transient, cell-scale indentations and protrusions along the epithelial surface (Fig. 2A), consistent with continuous mechanical interactions between epithelial cells and the BM. Only a minority of these local fluctuations consolidated into larger folds that seeded cleft formation, suggesting that the BM integrates concerted local inputs to drive tissue-level shape change.

**Figure 2.**
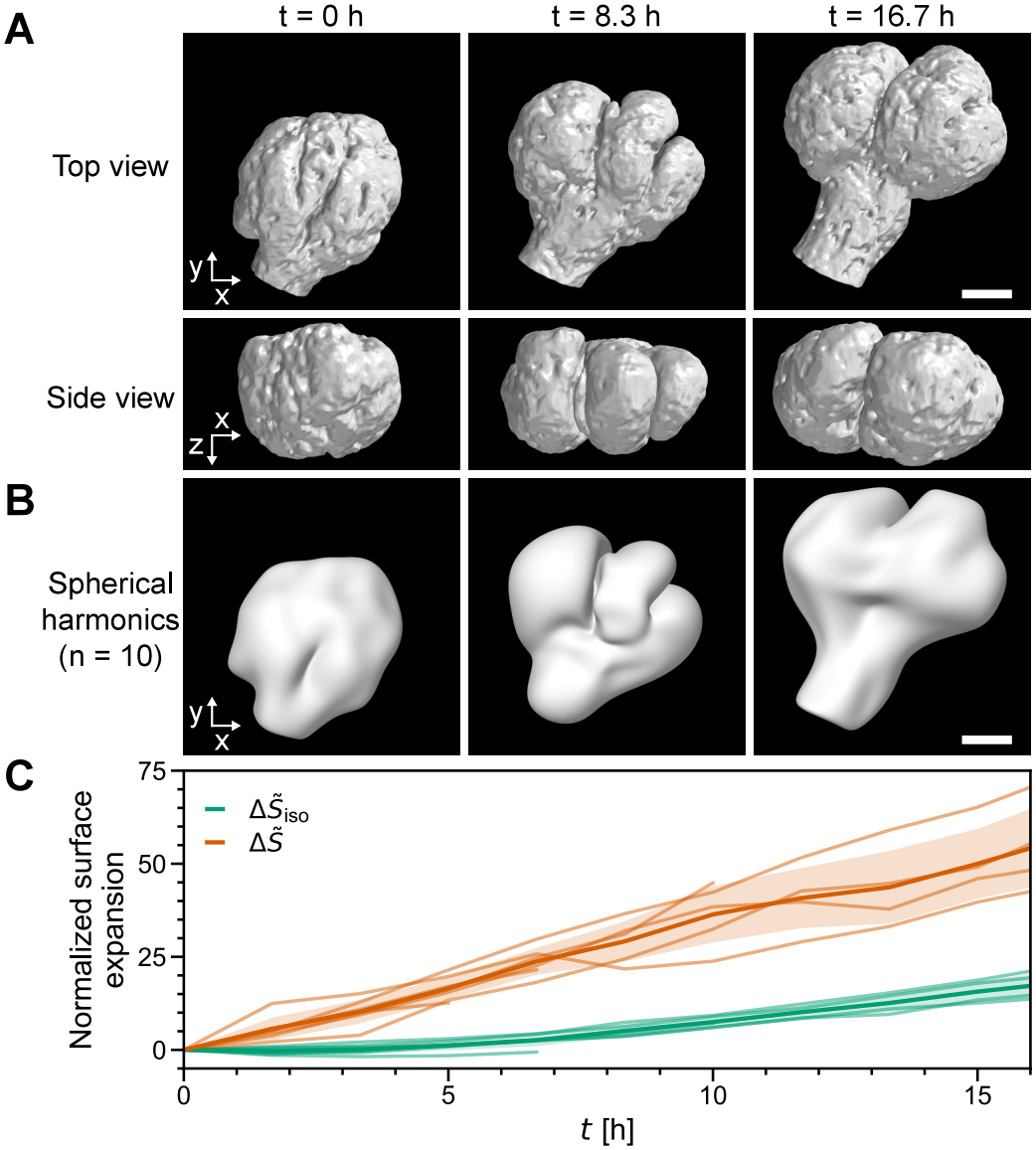
4D imaging of basement membrane dynamics during the onset of budding morphogenesis. (*A*) Top (*xy*, parallel to the mounting surfaces) and side (*xz*) views of the cleaned epithelial surface of control gland 241104-SMG5 at 0, 8.3, and 16.7 h from the first imaging frame. The same gland is illustrated in Fig. S4. Volumes were segmented from COL4A2-mNeonGreen and PNA fluorescence data (see *Methods*). (*B*) Spherical-harmonic reconstructions from the corresponding cleaned meshes, truncated at maximum degree *n* = 10. (*C*) Rescaled surface-area increase 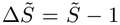 (orange) and isotropic surface-area increase 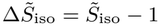 (green), shown as percentages and computed from post-processed meshes (*n* = 7 control glands; see *SI Appendix*). Thin curves represent individual glands; thick curves and shading show the mean and SD across available observations. Controls are also used in Figs. 4H and 5F. Scale bars: 50 *µ*m.

Branching morphogenesis increases the surface-to-volume ratio. To compare the growth of epithelial surface and volume, we defined dimensionless size factors

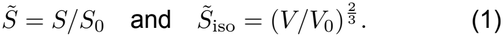

Here, 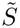 is the measured relative surface area, whereas 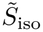 is the relative surface area expected from isotropic growth at the measured volume ratio. Measured surface expansion exceeded this isotropic prediction across the analyzed control glands (Fig. 2C). The qualitatively similar trajectories suggest a common growth pattern during early budding despite differences in initial gland morphology.

### Organ-scale budding and local BM deformations

The epithelial surface extracted from segmented volumes contains features ranging from organ-scale bud and cleft geometry to fine-scale undulations. To resolve these spatial scales, we represented the surface using spherical harmonics (*Methods* and *SI Appendix*). For simple starting states with few buds, low degrees (*n ≲* 10) capture coarse organ morphology, whereas higher degrees retain progressively finer features such as wrinkles, shallow clefts, and cell-scale irregularities. More complex starting geometries require correspondingly higher degrees for accurate reconstruction (Fig. 2B and *SI Appendix*).

Live imaging reveals rapid, transient BM undulations across the epithelial surface, alongside persistent changes in bud and cleft geometry (Movie S1). Both transient undulations and cleft formation involve local BM bending. The modest confinement imposed by mounting approximates that experienced by the gland *in vivo*. Under these conditions, bud splitting occurs predominantly in the whole-gland *xy* plane, motivating a two-dimensional model of how epithelial growth couples to BM stretching and bending.

### 2D computational model for budding morphogenesis

#### (i) Geometric representation

We develop a minimal interface model for a two-dimensional cross-section through a bud, taken parallel to the whole-gland *xy* plane. The BM is modeled as a deformable interface, which is discretized numerically as an open elastic filament of rest length *L*_0_ with both ends clamped in place, whereas the epithelium is represented by the enclosed area *A* of the contour obtained by joining the filament ends (Fig. 3A). In this description, the filament represents a cross-section of a thin elastic sheet, with implicit unit depth perpendicular to the model plane. We assume plane strain along this depth direction. The clamped ends represent the relatively static boundary between the bud and duct. The filament is discretized into *M* edges and *N* = *M* +1 nodes. The forces arising from BM elasticity and epithelial growth are obtained from a time-dependent potential ℰ, expressed in terms of node positions **x**, with contributions from the BM and the epithelium:

**Figure 3.**
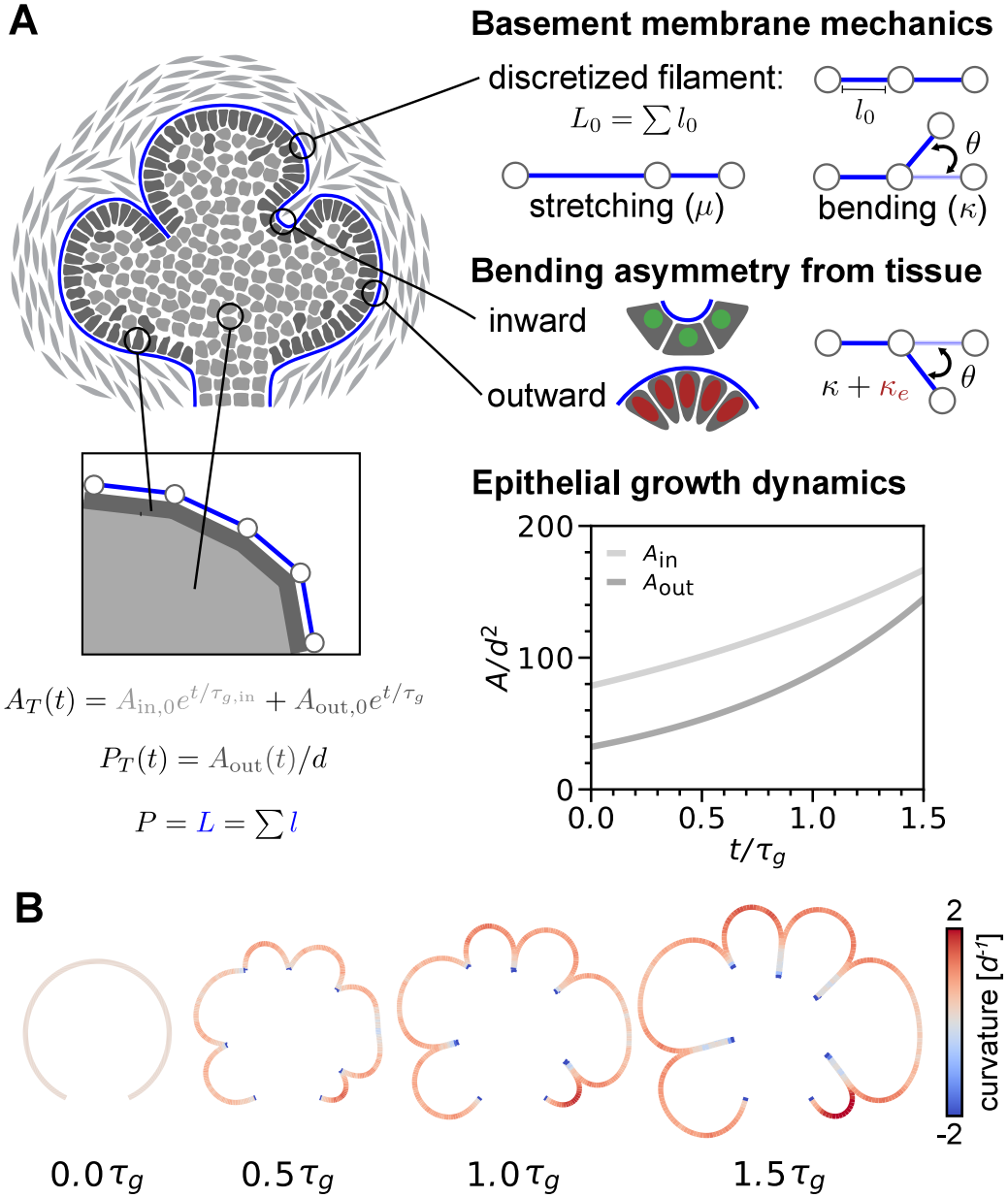
Two-dimensional interface model. (*A*) The BM cross-section is represented as an anchored elastic filament composed of nodes and edges. Mechanical forces act on the nodes. Two energy terms capture BM mechanics: stretching and bending. An additional asymmetric bending term models the influence of surrounding tissue on BM bending. The inner and outer epithelial areas grow exponentially with timescales *τ*_*g*,in_ and *τ*_*g*_, respectively. We set *τ*_*g*,in_ = 2*τ*_*g*_. Epithelial growth affects mechanics through two terms: one linking enclosed area to the total epithelial area (*A*_in_ + *A*_out_), and another linking the outer perimeter to the area of outer epithelial cells. (*B*) Time evolution of an anchored filament (*h* = 0.001, *τ*_*g*_ = 10^6^). Time is expressed relative to *τ*_*g*_; the *τ* used in the model figure labels denotes the time *t* in the text. Color indicates curvature.

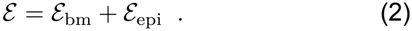

All energies and forces are defined per unit depth perpendicular to the model cross-section.

#### (ii) Mechanics of the BM (interface terms)

The BM resists in-plane stretching and bending (modeled here as curvature changes of the filament). The BM energy is decomposed into stretching (*ℰ*_*S*_) and bending (*ℰ*_*B*_) contributions, such that *ℰ*_*bm*_ = *ℰ*_*S*_ + *ℰ*_*B*_:

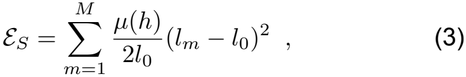

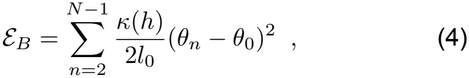

Here, *l*_*m*_ is the length of edge *m, θ*_*n*_ is the angle between adjacent edges at node *n, l*_0_ is the uniform rest length, *h* is the uniform BM thickness, and *θ*_0_ is the rest angle. The stretching and bending moduli are given by *µ*(*h*) = *Eh* and 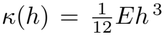. Here *E* denotes an effective elastic modulus. For a thin plate, like the BM, *E* = *E*_*y*_/(1 − *ν*^2^), where *E*_*y*_ is the three-dimensional Young’s modulus of the BM and *ν* is the Poisson ratio. The membrane is assumed to have no intrinsic curvature (*θ*_0_ = *π*).

The cleft in salivary gland budding is characterized by sharp inward bending. We hypothesize that this asymmetry arises from steric resistance of crowded nuclei in the outer cell layer against large positive curvature (outward bending) (Fig. 1B). To penalize outward bending more than inward bending, we augment the local bending stiffness when *θ*_*n*_ − *θ*_0_ > 0: *κ*_*n*_ ← *κ*_*n*_ + *κ*_*e*_ (sign convention chosen so that *θ*_*n*_ − *θ*_0_ > 0 indicates outward bending).

#### (iii) Growth loading from the epithelium (driving terms)

We drive expansion of the BM interface by epithelial growth, following the mechanism proposed in ^10^. Growth loads the interface through (i) near-incompressibility of the cell pack and (ii) differential adhesion that promotes spreading of proliferated outer cells along the BM. We encode these effects through area (*ℰ*_A_) and perimeter (*ℰ*_P_) contributions to the epithelial energy, such that *ℰ*_epi_ = *ℰ*_A_ + *ℰ*_P_:

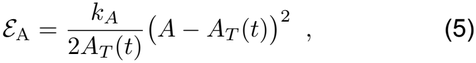

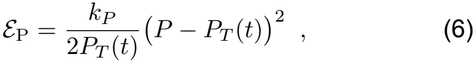

where *k*_*A*_ and *k*_*P*_ denote the resistance to area change and the tendency of outer cells to spread onto the BM, respectively; *A* and *P* are the current enclosed area and open filament length (with *P* = ∑ _*n*_ *l*_*n*_); and *A*_*T*_ (*t*), *P*_*T*_ (*t*) are the corresponding targets. We set *k*_*A*_ large to represent near-incompressibility of the cell pack. The target area

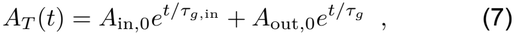

with *τ*_*g*,in_ = 2*τ*_*g*_, reflects slower growth in the inner bud cells relative to the outer bud cells ^10^. The target perimeter *P*_*T*_ (*t*) scales with the area of the outer epithelial layer,

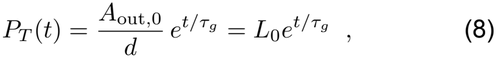

where *d* is a characteristic height of outer cells along the interface, and we choose *d* such that *A*_out,0_*/d* = *L*_0_ at *t*=0. This captures the tendency of low-E-cadherin, BM-adherent cells to spread tangentially. Together, *A*_*T*_ (*t*) and *P*_*T*_ (*t*) generate growth-induced tangential strain resisted by BM elasticity.

#### (iv) Dynamics and numerical scheme

To model the dynamics of the BM, we employ an overdamped Brownian dynamics framework in which inertia is neglected and filament motion results from a balance between elastic, dissipative, and active stochastic forces. The motion of node *n* in the discretized filament is governed by

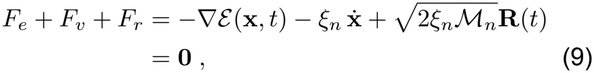

where *F*_*e*_ is the elastic force, *F*_*v*_ the viscous drag acting on a node, and *F*_*r*_ an active stochastic force describing cell-driven fluctuations. The nodal drag coefficient *ξ*_*n*_ is obtained from a drag per unit BM length *ξ*, according to *ξ*_*n*_ = *ξl*_0,*n*_, where *ξ* represents an effective interfacial friction that coarse-grains the dissipative effects of epithelial cell rearrangements required for BM motion and therefore scales with tissue viscosity. The stochastic force is driven by Gaussian white-noise vector **R**(*t*) with zero mean and no temporal correlations (⟨ **R**(*t*) ⟩ = 0; ⟨*R*_*i*_(*t*) *R*_*j*_(*t*^*′*^) ⟩ = *δ*_*ij*_ *δ*(*t − t*^*′*^)). The stochastic activity is weighted by segment length as ℳ_*n*_ = ℳ*l*_0,*n*_, where ℳ characterizes the intensity of cell-driven motions acting on the BM.

To prevent self-intersection of the filament, we introduce a short-range steric repulsion between nodes and edges along the outer perimeter following He et al. ^26^. Simulations are performed in nondimensional units based on an effective modulus *E*, a cell size *d*, and friction coefficient *ξ*, so that distances 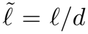, time 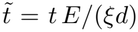, and energy 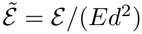.

#### (v) Model outcome

This explicit-interface formulation links BM properties (thickness *h*, bending asymmetry *κ*_*e*_) and epithelial growth parameters (*τ*_*g*,in_, *τ*_*g*_) to the emergence and sharpening of clefts, while remaining minimal enough to probe parameter dependence in 2D. By selecting appropriate parameters, the model reproduces key features of budding morphogenesis, where multiple small fluctuations across the interface consolidate into a few sharp inward clefts (Fig. 3B and Movie S4, left panel). These results suggest that salivary gland budding arises from a dynamic mechanical instability in which epithelial growth loads the BM faster than it can relax through changes in shape.

### Prediction and experimental validation for BM thickness-dependence

Our model exposes a key, experimentally tunable control knob: the effective BM thickness *h*, which sets the stretching modulus *µ ~ h* and the bending modulus *κ ~ h*^3^. To estimate how changing BM thickness affects budding morphogenesis, we simulated the model across a range of *h* while keeping all other parameters fixed. Increasing *h* results in fewer and shallower clefts. Beyond a thickness threshold *h*^*^, budding was completely arrested (Fig. 4A,D; Movie S4, middle panel).

**Figure 4.**
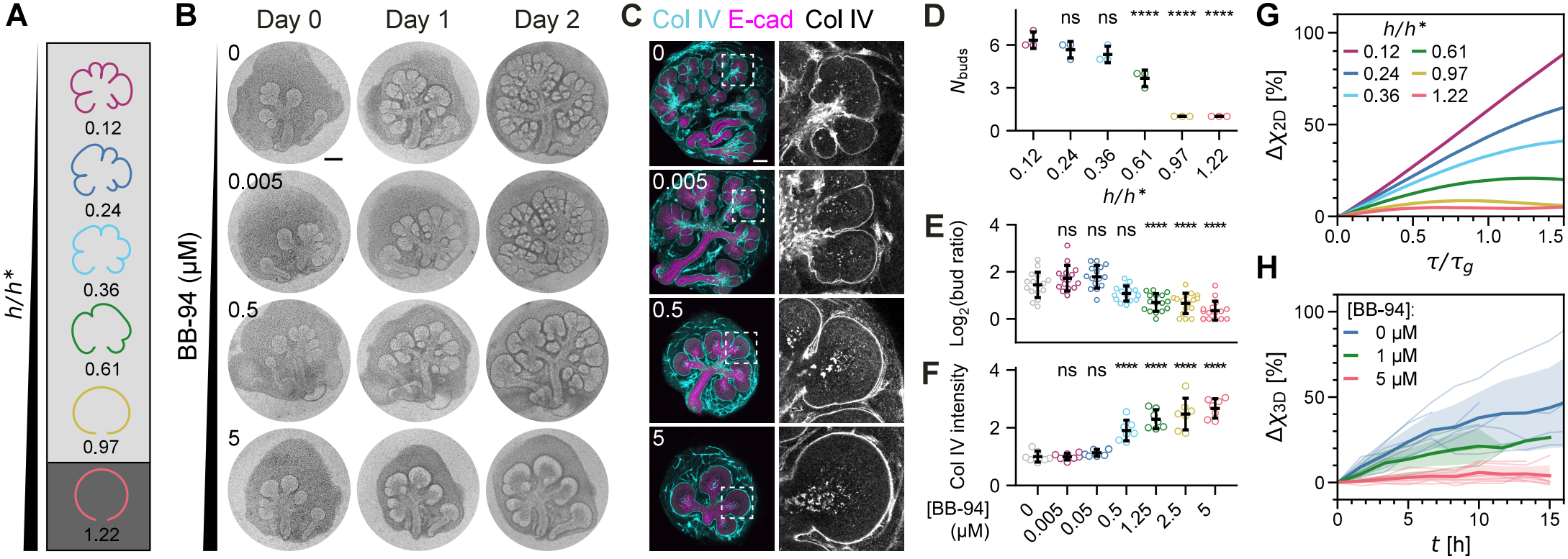
Basement membrane thickness and budding. (*A*) Simulated bud outlines at *τ*/*τ*_*g*_ = 1.5 for increasing thickness *h/h*^*^ at fixed *k*_*P*_ and *τ*_*g*_. Here *h*^*^ is the threshold thickness predicted by Eq. 12 at the same time point, so that 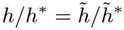. Light and dark gray shading marks *h* < *h*^*^ (budding predicted) and *h* > *h*^*^ (arrest predicted). (*B*) Phase-contrast images of salivary glands grown in the presence of BB-94, a broad-spectrum matrix metalloproteinase inhibitor, at the indicated BB-94 concentrations on days 0, 1, and 2. (*C*) Confocal images after approximately 24 h treatment: collagen IV (cyan) and E-cadherin (magenta) at left; boxed collagen IV regions enlarged at right. (*D*) Model bud counts at *τ*/*τ*_*g*_ = 1.5 for the same six effective thicknesses as A (*n* = 3 independent simulations per thickness). (*E*) log_2_ bud-count ratio (day 1/day 0); *n* = 16, 15, 15, 16, 16, 16, and 16 glands in ascending dose order, pooled from three experiments. (*F*) Collagen IV intensity relative to vehicle (*n* = 7 glands per dose; 12–15 line scans per gland). E and F use approximately 24 h treatments. In D–F, circles represent individual simulations (D) or glands (E, F); black marks and error bars show means and sample SD. Two-sided Dunnett tests compare each thicker *h* with *h* = 0.001 (D) or each nonzero dose with vehicle (E, F), with separate comparison families for each panel: ns, adjusted *P* ≥ 0.05; ****, adjusted *P* < 0.0001. Spearman correlations were *ρ* = −0.945, −0.711, and 0.886 for D, E, and F, respectively (*n* = 18 simulations, 110 glands, and 49 glands; all Holm-adjusted permutation *P* < 10^−5^). (*G*) Model acircularity change at the indicated effective thicknesses. Curves show the mean of three independent simulations per thickness; shaded bands indicate ±1 sample SD and are largely obscured by the mean curves because variability among replicates is small. Each simulation is referenced to its own initial acircularity. (*H*) Asphericity change during live imaging with 0, 1, or 5 *µ*M BB-94 (*n* = 7, 5, and 8 glands). Thin curves show individual glands; thick curves and shading show the mean and SD. Time zero is the first imaging frame; controls are shared with Figs. 2C and 5F. Scale bars: 100 *µ*m (B and C, left).

The origin of this thickness dependence can be understood by considering how BM elasticity modulates the perimeter expansion driven by epithelial growth. We estimate the realized perimeter *P* (*t*) from a quasistatic force balance at a given stage of growth, specified by the target perimeter *P*_*T*_ (*t*) ((8)). Balancing the elastic restoring force of the stretched BM against the growth-induced perimeter loading, *F*_S_ = −*F*_P_, where *F*_S_ = −*∇ℰ*_S_ and *F*_P_ = −*∇ℰ*_*P*_ ((3), (6)), yields the membrane stretch

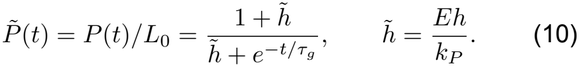

This expression reveals that the membrane stretch depends on the single dimensionless thickness parameter 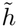, which measures the ratio of BM elasticity to growth-induced perimeter loading. Increasing 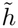 progressively suppresses perimeter expansion. To determine when budding ceases, we compare the realized perimeter stretch 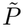 with the isoperimetric stretch

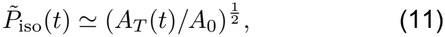

which approximates the minimum perimeter stretch required to accommodate area growth. Budding requires excess perimeter, 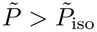. The arrest transition is therefore expected near 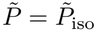. Substituting (10) yields

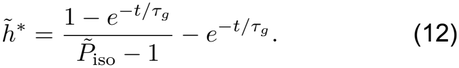

At fixed geometry, growth parameters, and observation time, Eq. (12) predicts a threshold value 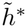. Budding is expected for 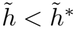, whereas for thicker membranes 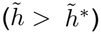 the realized perimeter approaches the isoperimetric limit required to accommodate area growth. Neglecting the chord length correction in the isoperimetric perimeter yields

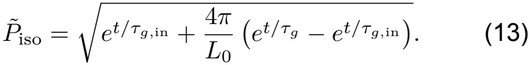

Evaluated at *t*/*τ*_*g*_ = 1.5, the predicted phase boundary agrees well with the simulated transition from asymmetric budding to ballooning in the {*k*_*P*_, *Eh*} plane (*SI Appendix*, Fig. S5), reflecting the balance between epithelial perimeter loading and BM resistance.

To experimentally test these predictions, we modulated effective BM thickness by titrating ECM protease inhibition (BB-94) in *ex vivo* salivary gland cultures. We observed a monotonic increase in collagen IV signal (proxy for thickness) and a concomitant, dose-dependent reduction in bud number and cleft depth, with apparent arrest beyond a critical range (Fig. 4B–C, E–F).

To compare the temporal evolution of morphology in the model and experiment, we quantified shape change using analogous geometric measures in two and three dimensions. In this framework, 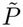 and 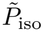 are the two-dimensional counterparts of the surface growth factors 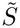 and 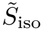 introduced in (1). In the 2D model, shape changes were quantified using the change in acircularity Δ*χ*_2*D*_ (*t*) = *χ*_2*D*_ (*t*) − *χ*_2*D*_ (0), where *χ*_2*D*_ *=* 1/ Ψ_2*D*_ − 1 and 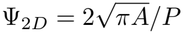. Here, *P* is the open filament length, and *A* is the area enclosed by the filament and its closing chord. Under the assumptions detailed in the *SI Appendix*, change in acircularity is approximately related to 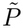 and 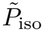 as

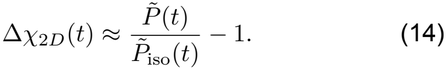

Thus, Δ*χ*_2*D*_ provides an approximate measure of excess perimeter available for bud and cleft formation. As BM thickness increases, perimeter expansion is suppressed, causing Δ*χ*_2*D*_ to decrease (Fig. 4G). In experiments, we quantified gland morphology using the corresponding change in asphericity Δ*χ*_3*D*_(*t*) = *χ*_3*D*_(*t*) − *χ*_3*D*_(0), with asphericity *χ* = 1/*ψ*_3*D*_ − 1 and sphericity 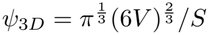. Rewriting the change in asphericity in terms of the surface growth factors in (1) yields

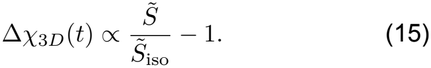

where the proportionality factor accounts for the non-spherical initial gland geometry (see *SI Appendix* for details). Thus, Δ*χ*_2*D*_ and Δ*χ*_3*D*_ provide analogous measures of excess interfacial growth in two and three dimensions, quantifying growth of the tissue boundary beyond that required to accommodate growth of the underlying tissue domain. BB-94 treatment reduced the increase in Δ*χ*_3*D*_ (Fig. 4H), consistent with the prediction that increased BM resistance limits excess interfacial growth.

Beyond suppressing excess interfacial growth, BM thickening is also expected to reduce local bending fluctuations. Because the bending modulus increases rapidly with thickness (*κ* ~ *h*^3^), membrane deformations become progressively more costly. Consistent with this prediction, live imaging of BB-94 treated glands revealed reduced amplitude and frequency of local bending fluctuations (Movie S2).

### Accelerated budding upon BM thickness restoration

The quasistatic force balance at the interface explains how epithelial growth is converted into the excess interfacial growth required for bud formation, but not the resulting pattern. To investigate how growth dynamics affect pattern formation, we simulated the model across a range of growth times *τ*_*g*_, while keeping all other parameters fixed, and found that increasing *τ*_*g*_ increases the characteristic bud spacing *λ* = *L*_0_/*N*_buds_ (Fig. 5A).

**Figure 5.**
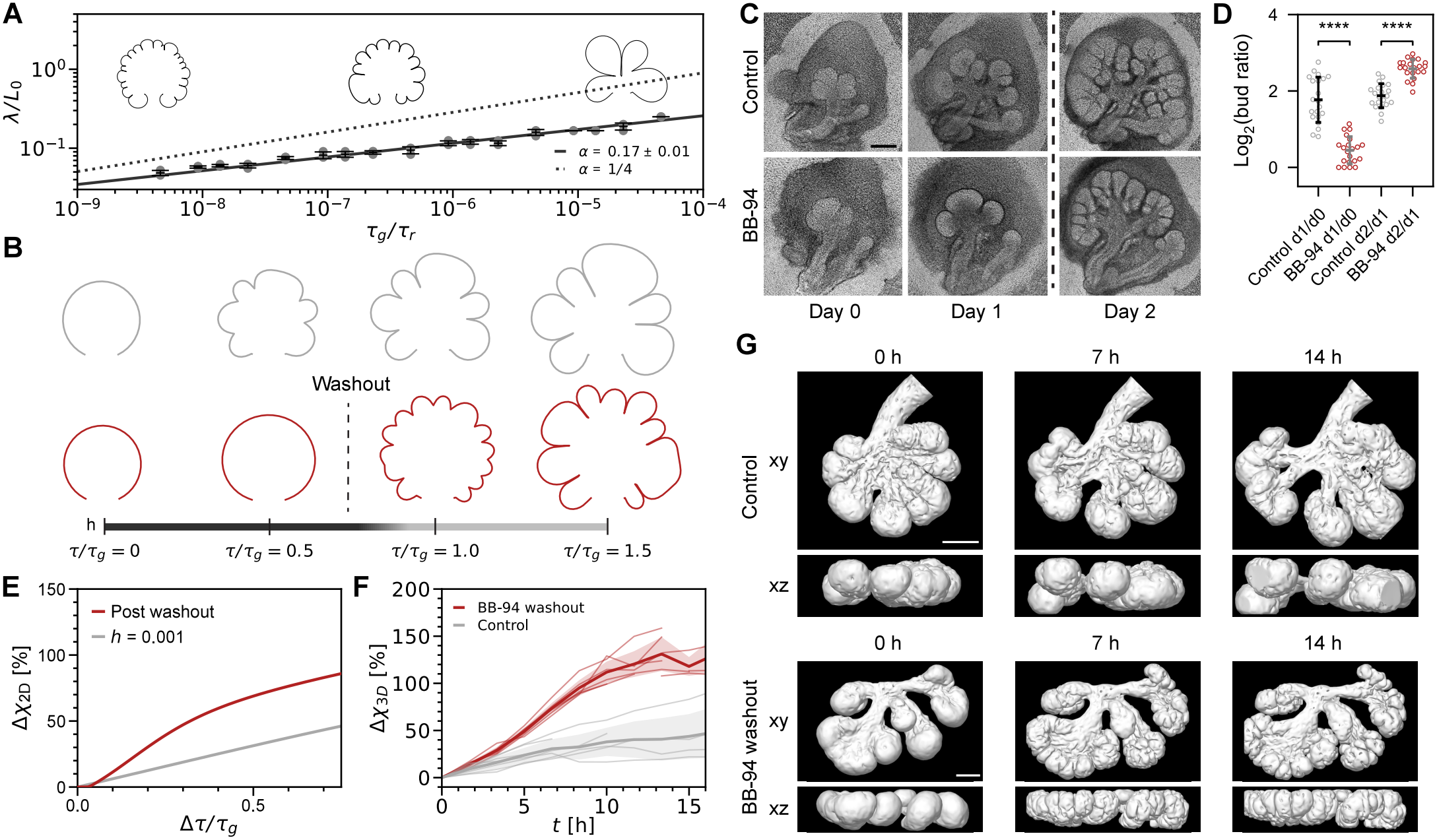
Budding after BB-94 washout and simulated membrane thinning. (*A*) Bud length scale *λ* as a function of prescribed growth time rescaled by bending relaxation time *τ*_*g*_ /*τ*_*r*_, with 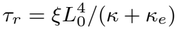. Solid line, power-law fit with exponent 0.17 ± 0.01; dotted line, predicted exponent 1/ 4. Error bars indicate SD. Examples use *k*_*P*_ = 0.01 and *h* = 0.001, with *τ*_*g*_ = 10^3^ (left), 10^5^ (middle), and *τ*_*g*_ = 10^7^ (right). (*B*) Simulated control at constant thickness *h* = 0.001 (top) and simulated washout (bottom). In the washout simulation *h* decreases exponentially from 0.015 toward 0.001 starting at *τ*/*τ*_*g*_ = 0.75 (dashed line). Shapes are shown at *τ*/*τ*_*g*_ = 0, 0.5, 1, and 1.5; the gray bar indicates *h* in the washout simulation (darker, thicker). (*C*) Phase-contrast images of vehicle-control glands and glands treated with 5 *µ*M BB-94 for approximately one day, followed by washout and another day of culture. The dashed line marks washout. (*D*) log_2_ bud-count ratios during treatment (day 1/day 0) and after washout (day 2/day 1). The same 21 glands per treatment contribute to both intervals (8 and 13 from two experiments). Circles represent glands; marks and error bars show means and SD. Gray, vehicle; red, BB-94/washout. Two-sided Welch’s *t*-tests compare treatments within each interval, with Holm correction across two comparisons; * * **, adjusted *P* < 0.0001. (*E*) Change in model acircularity after simulated washout (red), compared with the constant-thickness control at *h* = 0.001 (gray). Time and acircularity are reset at *τ /τ*_*g*_ = 0.75 for each simulation. Curves show the mean of three independent simulations per condition; shaded bands indicate ±1 sample SD and are largely obscured by the mean curves because variability among replicates is small. (*F*) Asphericity change during live imaging of eight washout glands (red) and seven controls (gray). Washout glands received 5 *µ*M BB-94 for approximately 24 h before washout immediately preceding imaging. Time zero is the first imaging frame. Thin curves show individual glands; thick curves and shading show the mean and SD across available observations. Controls are shared with Figs. 2C and 4H. (*G*) Surface renderings (*xy* and *xz* views) from live 4D imaging of control (top) and BB-94 washout glands (bottom) at 0, 7, and 14 h. Washout times are measured from BB-94 removal. Scale bars: 200 *µ*m (C); 100 *µ*m (G).

The origin of this dependence can be understood as a competition between the rate at which excess perimeter accumulates and the rate of bending relaxation. When excess perimeter accumulates faster than the BM can relax its shape, localized undulations develop into buds and clefts. Conversely, when bending relaxation dominates, the BM can accommodate growth through smooth deformations over larger length scales. To make this concrete, we consider the small-deflection bending response of the BM, approximated as an overdamped elastic filament in which bending forces are balanced by viscous drag,

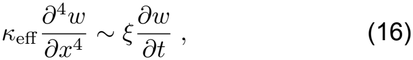

where *w*(*x, t*) is the normal deflection and *κ*_eff_ = *κ* + *κ*_*e*_. Since the deflection must absorb the excess perimeter, 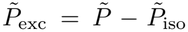, its rate is set by the fractional rate of excess perimeter growth 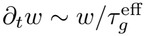, where

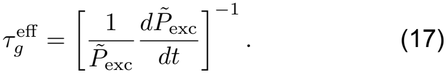

In addition, for a pattern of wavelength *λ*, 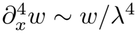. The balance then reads

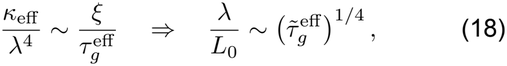

Where 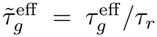 and 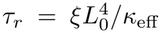 is the bending-relaxation time at the system scale *L*_0_. The pattern therefore selects the wavelength whose bending relaxation time matches the growth time. For fixed 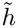, Eqs. (10) and (13) imply 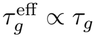 (*SI Appendix*), so that 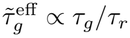. Consequently, Eq. 18 reduces to *λ/L*_0_ ~ (*τ*_*g*_/*τ*_*r*_)^1/4^. A power-law fit to the data in Fig. 5A yields an exponent of 0.17 ± 0.01, below the predicted 1/4, possibly reflecting finite-size effects and nonlinear effects from the area constraint neglected by the scaling argument. Nevertheless, the expected trend is captured: increasing *τ*_*g*_/*τ*_*r*_ shifts the system from a regime with multiple clefts toward the quasistatic limit, where the characteristic wavelength approaches the system size.

In the gland, perturbations that alter epithelial proliferation can also affect the cell rearrangements that contribute to mechanical relaxation, making the two timescales difficult to vary independently. However, since BM thickness controls to what extent epithelial growth is converted into excess interfacial growth, thinning the BM after a period of growth has the potential to decrease 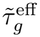 in two ways. First, a thinner BM is softer and offers less resistance to interfacial expansion, which permanently lowers 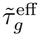. Second, the excess interfacial growth that the thick BM had been suppressing is released after thinning, causing a further transient decrease controlled by the thinning rate. Thinning thus probes the dynamic character of the instability without changing the intrinsic growth rate.

We tested this in the model by thinning the BM halfway through the simulation from a non-permissive value 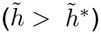 toward a permissive value 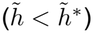 (Fig. 5B; Movie S4, right panel). Because 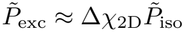, acircularity change reports on the excess perimeter. After thinning, acircularity rose more rapidly than in the constant-thickness reference (Fig. 5E), consistent with a transient burst of excess interfacial growth. This was accompanied by the emergence of numerous shallow clefts, which subsequently consolidated into fewer, deeper clefts.

This suggests that relieving BM constraints after a period of arrested budding should transiently accelerate cleft formation. We tested this in gland cultures by treating glands with 5 *µ*M BB-94 for approximately one day, followed by washout and another day of culture. Bud-count growth was strongly suppressed during treatment. After washout, the day-2/day-1 bud-count ratio exceeded that of vehicle controls, indicating a larger relative increase in bud number during the post-washout interval (Fig. 5C,D).

4D imaging immediately after washout provides insight into the dynamics of budding. Collagen IV signal at bud tips decreased and appeared to stabilize within 4–8 h. Within this same interval asphericity rose more rapidly in washout glands than in untreated controls (Fig. 5F). As in the model, multiple shallow clefts emerged and subsequently consolidated into fewer clefts (Fig. 5G, Movie S3). The rebound after washout supports the prediction that epithelial growth accumulated during budding arrest drives rapid cleft formation when BM constraints are relaxed. More broadly, these results show that budding depends on both the instantaneous BM thickness and the preceding growth history, consistent with a *dynamic* instability.

## Discussion

Here we combine volumetric live imaging of the basement membrane (BM) with quantitative surface analysis and a minimal, explicit-interface model to show that the onset of salivary gland budding is a *dynamic mechanical instability* of a growth-loaded BM. Bud splitting occurs predominantly in the whole-gland *xy* plane, alongside rapid, local BM deformations that generally remain transient. Building on these observations, our two-dimensional model, which keeps BM mechanics at the interface, recapitulates consolidation of many small fluctuations into a few inward clefts, predicts a thickness-dependent arrest of budding, and explains the *acceleration* of budding upon restoration of BM permissivity. Together, these results identify the BM as a collectively maintained, load-bearing interface that orchestrates self-organized tissue shape by coupling epithelial growth to time-dependent mechanical relaxation.

### Relation to previous two-dimensional interface models of wrinkling

Two-dimensional interface models serve as minimal systems for building intuition for growth-induced instabilities in development ^27,28^, including gyrification in brain morphogenesis ^29^, villus formation in the gut ^30,31^, and budding in lung morphogenesis ^32^. Broadly, these models fall into two categories. In *fully elastic* formulations ^29,33^, the onset and wavelength of the instability are set by elastic moduli and geometry and are time-independent for fixed parameters. In *viscoelastic* formulations, the surrounding medium can relax through flow, rendering the instability explicitly time-dependent and its wavelength dependent on growth rate, as observed in mesenchyme-free airway epithelium ^32^. Similar rate-dependent behavior can be observed for the compression of viscous or elastic sheets floating on viscous media ^34–36^. Earlier models of salivary gland clefting treated the epithelium and mesenchyme as viscous fluids deformed by prescribed clefting forces ^37^ or simulated cleft progression with a cell-based model ^38^; neither treated the BM as an elastic interface loaded by growth. Our approach shares the parsimony of these minimal models but its connection to the experimental system differs in three respects. First, we model the *BM itself* as an active mechanical interface that converts growth into shape; related approaches treat the ECM as an elastic constraint on a growing epithelium ^18,39^. Second, we encode the asymmetric response of connecting tissue layers through an outward-bending bias. Importantly, this asymmetry is not required for bud formation itself: even with symmetric bending, asymmetric buds emerge from the combination of area growth and the near-incompressibility constraint of the gland interior [see SI]. Third, we interpret the slow bending-mode relaxation of the BM as mediated by rearrangements of the thick fluid-like epithelium ^10,11^, with the BM itself remaining elastic. Previous work instead considered thin elastic epithelia, with relaxation attributed to the surrounding mesenchyme or growth medium ^32^. The result is a minimal, mechanistically interpretable route to budding in which BM properties directly regulate excess interfacial growth, linking interface mechanics to tissue-scale pattern variables such as cleft number and bud spacing. A comparable competition appears in pancreatic organoids, where the balance between cell-cycle duration and lumen pressure determines whether lumina remain spherical or adopt complex shapes ^40^.

### BM turnover and the meaning of effective thickness

BM structure *in vivo* is continuously remodeled by concurrent proteolysis and deposition ^19,20,41^. Rather than modeling these turnover processes explicitly, we coarse-grained their net mechanical consequences into an *effective* BM thickness *h*_eff_ that sets the stretching modulus 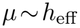 and the bending modulus 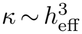. Inhibiting protease activity can increase *h*_eff_ in two ways: (i) by increasing physical thickness (shifting the balance between proteolysis and deposition), which is approximated by collagen IV intensity; and (ii) by increasing effective interaction strength among BM components (e.g., crosslinking, packing, microperforation density, attachment to epithelium), which is not directly captured by fluorescence measurements ^16,42^. This helps reconcile the observation that reproducing complete arrest in the model required an apparent ~ 10-fold increase in *h*_eff_, whereas BB-94 nearly arrested budding while increasing collagen IV fluorescence intensity by only ~ 2.7× relative to control (Fig. 4). Thus, *h*_eff_ should be interpreted as a composite parameter reflecting both thickness and microstructural interaction strength. This coarse-graining also provides a route to include explicit turnover by allowing *h*_eff_(*t*, **s**) to evolve via protease-limited kinetics on the BM surface **s**, effectively tuning the ratio of growth to relaxation timescales. Our results suggest testable predictions: increasing protease activity should transiently lower *h*_eff_, amplify bending modes, and advance cleft nucleation; conversely, inhibiting protease activity should raise *h*_eff_ and delay or arrest budding unless compensated by faster growth.

### Accelerated budding upon release of stored branching potential

We observe that budding proceeds *faster* once BM permissiveness is restored after protease inhibitor washout, echoing acceleration after collagenase washout reported previously ^10^. In both cases, acceleration reflects the rapid release of *stored branching potential*. During budding arrest, either through excessive stabilization of the BM with BB-94 or BM disruption with collagenase, surface-derived low-E-cadherin cells accumulate beneath the epithelial surface but cannot expand tangentially. Continued epithelial growth therefore builds a deficit in surface expansion. Upon restoring permissiveness, the accumulated cells can spread along the BM, allowing rapid surface expansion: numerous shallow clefts appear and then consolidate into fewer, deeper clefts. Mechanistically, the two perturbations restrict surface expansion through distinct routes: BB-94 by limiting BM remodeling and deformation, and collagenase by removing structural support for the surface cell sheet. Both perturbations highlight that branching requires a *controlled range* of BM mechanics: strong enough to maintain epithelial integrity, yet sufficiently compliant and remodelable to permit rapid tangential expansion. The rebound also parallels the branching-delayed random walk proposed for the salivary gland, in which sterically inhibited tips resume branching as constraints ease ^4^; BM mechanics may be one physical source of such delays.

In summary, by explicitly modeling the BM as the growth-loaded interface, we provide a compact, experimentally anchored explanation for how local remodeling dynamics govern the onset and tempo of budding. Two local rules for tip splitting follow: BM resistance to stretching must fall below a threshold set by growth loading for a bud to split (onset), and faster loading relative to BM shape relaxation yields faster splitting into more clefts (tempo). Rules of this kind offer a mechanical basis for the tip-splitting step that statistical theories of branching take as an input ^3,4^. This perspective yields testable predictions for how protease activity and BM thickness set instability thresholds and rates, and it offers design principles for engineering branching epithelia: tune interfacial stiffness and turnover to control the balance between growth-driven loading and the mechanical relaxation of BM shape. Future work extending the interface-centric framework to three-dimensional shells and spatially patterned turnover should clarify how local BM heterogeneity steers branch positioning in complex organ geometries. Because every branched organ starts with a lumen or forms one as it develops, a model that balances growth against the BM on one side and luminal pressure on the other ^40,43^ could bring branching and lumen formation into a single mechanical framework.

## Materials and Methods

### Salivary Gland Dissection and Culture

All animal procedures were approved by the Janelia Research Campus Institutional Animal Care and Use Committee under protocol 25-0279 (previous protocol 22-0230). Wild-type assays used CD-1 outbred mice purchased from Charles River. Experiments using fluorescent basement membrane labeling used homozygous *Col4a2*-mNeonGreen mice on an FVB background.

Mouse submandibular salivary glands were dissected from E12–E13 embryos using fine forceps (e.g., Fine Science Tools, 11251-20) under a dissecting microscope, following established protocols ^10^. Dissected glands were cultured at 37°C in a humidified incubator containing 5% CO_2_. For culture, each gland was placed on a 13 mm diameter polycarbonate filter with 0.2 µm pores (Cytiva, 10417001), which floated on 1–2 mL of organ culture medium in a 35 mm tissue culture dish (e.g., Corning, 430165). The medium comprised DMEM/F-12 (Thermo Fisher, 11039047) supplemented with 2 mM L-glutamine (Thermo Fisher, 25030081), 150 µg/mL vitamin C (MilliporeSigma, A7506), 50 µg/mL transferrin (MilliporeSigma, T8158), and 1× PenStrep (Thermo Fisher, 15140163).

### Basement Membrane Labeling

Basement membranes were fluorescently labeled using an in-house *Col4a2*-mNeonGreen knock-in mouse line, which is available from the corresponding authors upon request. A detailed description of the line is in preparation. To selectively highlight epithelial basement membranes, glands were pre-incubated for 1–2 hours with 20 µg/mL Cy3-labeled peanut agglutinin (PNA; Vector Labs, CL-1073-1). During live imaging, 10 µg/mL PNA-Cy3 was maintained in the medium.

### Protease Inhibition and Washout

BB-94 (Selleckchem, S7155) was prepared as a 5 mM stock in DMSO and diluted into culture medium, with a final DMSO concentration of up to 0.1%. For dose-response measurements of bud number and collagen IV intensity, glands were treated with DMSO vehicle or 0.005, 0.05, 0.5, 1.25, 2.5, or 5 *µ*M BB-94 for approximately 24 h. Bud numbers were recorded before and after treatment, and glands for collagen IV measurements were fixed after treatment.

For washout experiments, glands were treated with 5 *µ*M BB-94 for approximately 24 h and washed three or four times with 2–4 mL of fresh medium per wash, depending on dish capacity, with minimal incubation between washes. The final wash was replaced with fresh medium. In live-imaging experiments, glands were mounted and their stage positions recorded before transfer to the hood for washing; BB-94 was washed out immediately before imaging, which began within 10 min of the final wash. Washout bud-count assays included images before treatment, after approximately 24 h of treatment, and after a further approximately 24 h following washout.

### 4D Salivary Gland Imaging

For live imaging, glands were mounted between a polycarbonate filter and an imaging-compatible bottom (coverslip glass or Lumox foil base), separated by a 120 µm thick double-sided adhesive imaging spacer with a 9 mm diameter opening (Grace Bio-Labs, 654002). Imaging spacers were sterilized with 70% ethanol before being attached to the coverslip glass bottom of a 50 mm MatTek dish (MatTek, P50G-1.5-30-F) or the foil base of a 35 mm Lumox dish (Sarstedt, 94.6077.333). A 5–10 µL droplet of organ culture medium was added to the opening of the imaging spacer, and glands on the 13 mm filter were immediately inverted onto the spacer. Mounting was performed at least 2 hours prior to imaging to allow the glands to adapt to the confined environment. After mounting, 3–5 mL of medium was added on top of the filter.

Live two-photon microscopy was carried out using a Nikon AX R MP microscope equipped with a 40× water-immersion objective (NA 1.15, Apo LWD) and a Chameleon Discovery NX laser (Coherent). For two-photon excitation, the tunable laser was set to 930 nm for the Col4a2-mNeonGreen channel, while the fixed 1040 nm laser was used for the PNA-Cy3 channel. Image acquisition was controlled by Nikon NIS-Elements software. Two-channel time-lapse series were acquired by resonant bidirectional scanning with twofold line averaging, using lateral pixel sizes of approximately 0.6–1.5 *µ*m and a *z* spacing of 1 *µ*m at 5-min intervals. Stack depth and recording duration varied by dataset. Non-descanned GaAsP detectors were used, with both detector gains set to 60%. Emission windows were 500–550 nm for Col4a2-mNeonGreen and 575–625 nm for PNA-Cy3; instrument laser-power settings were 10% at 930 nm and 5% at 1040 nm, respectively. The axial focus was stabilized using Nikon’s perfect focus system (PFS), and water immersion was replenished every 40–60 minutes using Nikon’s automated water immersion dispenser.

During live imaging, samples were maintained at 37°C, 50% humidity, and 5% CO_2_ within a custom-built environmental chamber made of black Lucite (Precision Plastics Inc.) integrated with the microscope system. Temperature and humidity were regulated by heated, humidified circulating air (World Precision Instruments, Model 98736-3), while CO_2_ levels were controlled via a CO_2_ controller (BioSpherix, Model P120).

### Immunostaining

Salivary glands were fixed directly on the polycarbonate filter used for culture by replacing the medium beneath the filter with 1 mL of fixative (4% paraformaldehyde in PBS; Electron Microscopy Sciences, 15710). Fixation was carried out for 1 hour at room temperature (RT) or overnight at 4°C. After fixation, the glands were carefully detached from the filter using forceps (e.g., Fine Science Tools, 11251-20) under a dissecting microscope and transferred into custom-made sample baskets placed in PBS within a 35 mm dish. The sample baskets were custom-made to fit into the wells of a 24-well plate (e.g., Corning, 3524). For subsequent washes and staining, each basket was moved to a well of the 24-well plate.

The fixed glands in baskets were permeabilized with PBSTx (PBS containing 0.2% Triton X-100; Thermo Fisher, 28314) for 30 minutes at RT, then blocked in 5% donkey serum (Jackson ImmunoResearch, 017-000-121) in PBSTx for 2 hours at RT. They were incubated with primary antibodies (see below for concentrations) diluted in PBSTx for 2 days at 4°C. After four 15-minute washes in PBSTx at RT, samples were incubated with donkey secondary antibodies against the appropriate primary-antibody species (Jackson ImmunoResearch; 1:200, 1.5–3 *µ*g/mL) diluted in PBSTx for 2 days at 4°C. This was followed by four additional 15-minute washes in PBSTx at RT, a final rinse in PBS, and mounting under a dissecting microscope.

To preserve fluorescence and minimize compression, samples were mounted in 10–20 µL antifade mountant (Thermo Fisher, P36930), supported by an imaging spacer (Grace Bio-Labs, 654004) attached to a glass slide (Thermo Fisher, 3011-002).

Antibodies used include: rat anti-E-cadherin (Thermo Fisher, 13-1900; 1 µg/mL), goat anti-collagen IV (Millipore-Sigma, AB769; 2 µg/mL), and rabbit anti-laminin (Sigma-Aldrich, L9393; 2.5 µg/mL).

### Image Restoration and 3D Segmentation

Low-SNR COL4A2-mNeonGreen and PNA-Cy3 image volumes were restored using a custom-trained 3D residual channel attention network (3D-RCAN) ^22^. Epithelial volumes were segmented using Cellpose-SAM ^24^, fine-tuned on 2D sections from manually curated reference volumes and additional manual annotations. A separate benchmark model was evaluated on five held-out volumes from glands represented in training; the production model used the full annotation set (Fig. S1C–D). Segmented volumes were converted to triangular surface meshes and processed to repair artifacts and obtain closed surfaces (Fig. S2). Training, annotation, inference, benchmarking, data curation, and mesh-processing procedures are detailed in the *SI Appendix*.

### Spherical harmonics

Processed, closed genus-0 gland surfaces were mapped to the unit sphere using the spherical density-equalizing map method ^44^. The Cartesian coordinate functions were expanded in spherical harmonics ^45^ and truncated at maximum degree *n*, with larger *n* retaining finer surface detail (Figs. S3 and S4). Parameterization, basis definitions, coefficient calculation, and reconstruction settings are detailed in the *SI Appendix*.

### Quantification and Statistical Analysis

Epithelial surface area and enclosed volume were measured from processed meshes using trimesh; size factors and asphericity were calculated as defined in the Results. Model acircularity was calculated directly from the simulated open-filament length and enclosed area, excluding the short, fixed closing chord from the perimeter. Shape changes were measured relative to the initial frame; changes in acircularity were plotted as 100 × Δ*χ*_2*D*_. Bud counts were performed on images assigned randomized filenames. A bud was counted when its convex edge extended over at least one-third of a circle. Filenames were decoded after counting, and the bud-count ratio was log_2_-transformed separately for each gland before averaging.

Collagen IV intensity was measured in raw, unsaturated images acquired with identical settings. Ten or more line regions of interest were manually drawn at the bud of each gland in ImageJ on individual *z* planes. Intensity profiles were sampled with a 3-pixel line width and 1-pixel steps, weighting pixels by their fractional coverage. Background was estimated as the lowest mean over a sliding window spanning 30% of the profile (at least two samples). Profiles with their maximum in the first half were excluded. Background-subtracted signal was summed between the minima on either side of the profile maximum within six sampling steps. Retained profile integrals were averaged within each gland and normalized to the mean of the vehicle-control gland means; each plotted point represents one gland.

Analyses used Python. Two-sided single-step Dunnett tests compared five thicker *h* values with *h* = 0.001 (Fig. 4D) and six nonzero BB-94 concentrations with DMSO vehicle (Fig. 4E,F). Family-wise *α* = 0.05 was controlled separately for each panel, without additional Holm correction. For Fig. 5D, two-sided Welch’s *t*-tests compared control and BB-94 within each interval, with Holm correction across the two comparisons. Both tests assumed independent observations and approximately normal within-group errors; Dunnett tests additionally assumed a common variance.

Monotonic associations in Fig. 4D–F were assessed using Spearman correlations and two-sided permutation tests with 999,999 outcome permutations, preserving ties (random seed 20261018). Permutation *P* values were (*b* + 1)/(*B* + 1), where *B* = 999,999 and *b* counts permutations with absolute correlation at least as large as observed. Holm correction covered the three trend tests, separately from the pairwise comparisons.

Each simulation or gland contributed one value per comparison; ratios retained within-gland matching across days. Cohorts were pooled without cohort or plate covariates. Legends specify sample sizes; error bars show sample SD. Shaded bands in the experimental mesh time courses (Figs. 2C, 4H, and 5F) show population SD across available observations. Model acircularity bands show sample SD across three independent simulations.

## Data and Code Availability

Raw and denoised 4D image datasets, segmentation masks, annotated training and benchmark volumes, processed meshes, and trained 3D-RCAN and Cellpose-SAM models are available in the Janelia institutional Figshare collection at https://doi.org/10.25378/janelia.c.8770956.

Code for 3D-RCAN application, Cellpose-SAM training and benchmarking, and experimental and model plot reproduction is available at https://github.com/shaohewanglab/Tauber2026.

Computational model code is available at https://github.com/mahadevan-harvard/salivarygland-morphogenesis.

The code versions corresponding to the accepted manuscript will be archived in Zenodo upon acceptance, and the archive DOIs will be included in the published article.

## Acknowledgements

We thank A. Stark and M. Leonard of Janelia Project Technical Resources for manual annotation of epithelial segmentations. We also thank the Janelia Gene Targeting and Transgenics team for assistance in generating the *Col4a2*-mNeonGreen knock-in mouse model. Large language models were used for language editing and coding assistance; the authors reviewed the resulting text and code, verified the analytical results, and take full responsibility for the final manuscript. This work was supported by the Howard Hughes Medical Institute (E.A.M., C.S., and S.W.), an EMBO Postdoctoral Fellowship (ALTF 2022-7; J.T.), the Croucher Tak Wah Mak Innovation Award (G.P.T.C.), and the Simons Foundation and the Henri Seydoux Fund (L.M.).

## Significance Statement

Salivary glands form branched structures by repeatedly splitting growing buds, but the physical basis of this process remains unclear. We imaged the basement membrane, a thin extracellular sheet surrounding the epithelium, in living mouse salivary glands. A simple two-dimensional model suggests that budding can emerge when growth strains this sheet faster than it can relax by bending. In cultured glands, inhibiting matrix-degrading enzymes suppresses budding, and removing the inhibitor accelerates it. These responses are qualitatively consistent with the model. The findings suggest how interactions between tissue growth and extracellular matrix mechanics can regulate organ shape, providing a framework for investigating the physical control of branching.

## Author Contributions

J.T., S.W., and L.M. conceived and designed the research. J.T. and L.M. developed the theoretical framework, and J.T. led the modeling and simulations. E.A.M. and S.W. designed and performed experiments. J.T., E.A.M., and S.W. performed image processing and quantitative analysis. C.S. contributed to segmentation and model-training methods. J.C., H.L., and G.P.T.C. performed mesh processing and spherical harmonic analysis. J.T. and S.W. prepared figures and wrote the manuscript with input from G.P.T.C. and L.M.

## SI Appendix

### 1 Image restoration and epithelial segmentation

#### 1.1 3D-RCAN training and inference

The 3D-RCAN model ^22^ was trained using paired low- and high-SNR images of *Col4a2*-mNeonGreen salivary glands fixed in 4% paraformaldehyde for 1 h at room temperature or overnight at 4°C and mounted in PBS. Images were acquired at 930 nm using galvanometer scanning. Low-SNR images used 5% or 8% laser power, a 2 *µ*s pixel dwell time, and no line averaging; high-SNR images used 15% or 20% laser power, a 4 *µ*s dwell time, and fourfold line averaging. At each *z* position, low- and high-SNR images were acquired sequentially before advancing to the next plane, without additional registration. The training and validation sets comprised 20 and 6 paired volumes, respectively.

The network used five residual groups with five residual blocks per group, 32 feature channels and a channel-reduction ratio of 8. The configured patch size was 64 × 128 × 128 voxels (*z, y, x*); the training code automatically reduced it to 61 × 128 × 128 to fit the training and validation volumes. Raw and target volumes were independently normalized by mapping the 2nd and 99.9th intensity percentiles to 0 and 1. Patch sampling favored patches in which at least 50% of target voxels exceeded normalized intensity 0.25, with a maximum of 512 sampling attempts before accepting the last patch. Augmentation used random multiples of 90° rotation in the *xy* plane and random flips along the *y* and *z* axes after rotation.

Training used Python 3.7.12, TensorFlow 1.13.1, and Keras 2.2.4 on a Linux computing cluster. Optimization used Adam with mean absolute error loss and an initial learning rate of 10^−4^ halved every 75 epochs. The training schedule used a nominal budget of 400 patches per epoch. The run completed 192 of 300 planned epochs. The epoch-165 checkpoint, which had the lowest validation loss, was used for inference (model `RCAN-denoise-SMG-BM`). Both COL4A2-mNG and PNA-Cy3 channels were restored with this model. Each input volume was percentile-normalized as above and processed in overlapping blocks. Overlapping predictions were blended linearly and saved as unsigned 16-bit images.

#### 1.2 Reference annotation and preparation of training sections

The rule-based draft segmentation used `scikit-image`^46^ and `ITK` ^47^ and was adapted from RACE ^25^. Denoised images were rescaled using their 0.5th and 99.5th intensity percentiles. Non-epithelial collagen IV signal was removed using PNA signal or the previous frame’s segmentation. A Hessian-based objectness filter ^48^ enhanced sheet-like signal, followed by subtraction of the local mean. Thresholding and morphological reconstruction in the *xz* and *yz* planes generated a basement membrane mask. Slice-wise morphological filling produced a draft epithelial mask, which seeded watershed refinement. Hole filling and pruning completed the draft segmentation. Reference masks were manually curated in Amira while viewing both the COL4A2-mNeonGreen and PNA-Cy3 image stacks. The unannotated base of the primary duct was excluded by volume-specific cropping.

The 20 annotated two-channel volumes, each 166 × 512 × 512 voxels, were normalized per channel using Cellpose’s `normalize_img` (1st and 99th percentiles over the stack). From each cropped volume, 10 planes were sampled in each of three orthogonal orientations at evenly spaced positions with integer offsets from −2 to +2 planes. Thus, each volume contributed 30 sections. The volume-derived masks retained a binary foreground label; sections with fewer than four foreground pixels were set to empty. A zero-valued third channel was appended to each image. Additional low-SNR sections were manually annotated by Shaohe Wang using the Cellpose GUI, with their masks labeled by connected component before incorporation into the training set.

#### 1.3 Cellpose-SAM fine-tuning and 3D inference

Models were fine-tuned from pretrained `cpsam` weights ^24^ using Cellpose 4.0.4 and PyTorch 2.7.1. Training used AdamW for 100 epochs, 50 images per epoch, batch size 1, learning rate 10^−5^, weight decay 0.1, `min_train_masks=0`, and no additional normalization. The models were trained using 2D slices taken from all three orthogonal views of the 3D segmented volumes. The production model, `SMG-BM-v0907`, used 836 sections, comprising 600 sections from the annotated volumes and 236 additional manual examples. The benchmark model, `SMG-BM-15V`, used 450 sections sampled from 15 volumes; the remaining five volumes were held out from its training. Held-out volumes were selected at separated time points from glands represented in training.

Voxel calibration was obtained from the original ND2 metadata and retained in ImageJ-compatible TIFF metadata or supplied separately for earlier datasets. For inference, each time point’s two channels were stacked and normalized as above. Segmentation operated on the native image grid without explicit anisotropy resampling. Cellpose was run with `do_3D=True`, `z_axis=0`, `channel_axis=-1`, `batch_size=64` and `normalize=False`. The epithelial foreground was taken directly from `flows[2] > 0`, rather than the returned instance labels. Binary hole filling used a 3 × 3 × 3 structuring element; retention of the largest connected component produced the final 8-bit mask.

#### 1.4 Voxel-wise evaluation

The benchmark model used the same inference and mask post-processing operations as the production workflow. Evaluation was restricted to the annotated region by assigning the appropriate crop to each volume. True-positive (TP), false-positive (FP), and false-negative (FN) voxel counts defined foreground-normalized error and intersection-over-union:

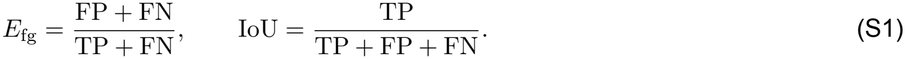

The error is normalized by the reference foreground volume. The benchmark evaluates the 15-volume training configuration; the production model includes the full annotation set. Across the held-out volumes, mean foreground-normalized error was 0.0276 and mean IoU was 0.9729 (Fig. S1).

### 2 Surface processing and spherical harmonic analysis

#### 2.1 Data curation

Datasets were screened to identify time points for which the entire gland remained within the field of view (FOV). The analyzed glands included both single buds and branched glands with multiple buds. Frames in which any part of the gland extended substantially beyond the image boundaries, thereby compromising accurate surface-area measurements, were excluded from surface analysis. Because our analysis focused on the epithelial buds, the primary duct was removed from the segmented volumes. A two-dimensional clipping mask matching the dimensions of the xy-plane was generated manually from maximum-intensity projections of the first and last time points included in the analysis using `napari` ^49^. This mask was extended along the z-axis and applied to all segmented volumes, creating a clean interface while minimizing interactions with the image boundaries. For some larger glands, the complete organ could not be captured within the available FOV. In these cases, the portion of the gland contained within the imaging volume was isolated using the same clipping procedure. The rationale for clipping, as well as any dataset-specific inclusion or exclusion decisions, is provided alongside the corresponding dataset.

#### 2.2 Mesh construction and preprocessing

The Marching cubes method ^50^ was first used to convert binary epithelial volumes into triangular surface meshes using `scikit-image`^46^. Quadric mesh decimation and mild Taubin smoothing ^51^, implemented in `Open3D` ^52^, were applied to reduce mesh complexity and facilitate subsequent processing. Mesh repair was then performed with high- and low-resolution voxelization steps combined. Specifically, the low- and high-resolution voxel grids contained 150 and 300 cells, respectively, along the maximum mesh extent *L*_max_, i.e., *h*_low_ = *L*_max_/150 and *h*_high_ = *L*_max_/300 = *h*_low_/2. The two resolutions were fixed across samples and time points within the dataset. For datasets acquired at different native spatial resolutions, the grid sizes may be co-scaled to maintain a comparable physical voxel size and approximately the same 2 : 1 low-to-high grid-spacing ratio.

High-resolution information was retained in designated contact regions where coarse voxelization would otherwise bridge an existing surface cleft, while the low-resolution grid was resampled and used elsewhere to close segmentation-related holes. Let *H*(**x**) denote the high-resolution occupancy and *L*_↑_(**x**) the low-resolution occupancy resampled onto the high-resolution grid. Candidate contact regions were defined as

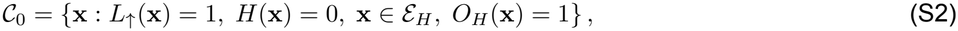

where *ℰ*_*H*_ denotes exterior high-resolution free space and *O*_*H*_ requires high-resolution surface support on opposing sides of the candidate voxel within a seven-voxel neighborhood. Connected candidates containing fewer than 18 voxels or spanning fewer than three voxels were discarded. The retained contact mask was expanded using a spherical dilation of radius four high-resolution voxels. Persistent elongated folds were detected independently across graph-smoothing scales of 4, 10, 22, and 40 iterations; their core mask was dilated by one high-resolution voxel, with a four-voxel protection band used during coarse-to-fine reconstruction.

Rather than globally dilating the low-resolution volume, morphological closing was applied outside these protected regions. A spherical structuring element of radius three high-resolution voxels was used to close small segmentation-related defects, while protected clefts and folds remained constrained by the high-resolution representation. The fused surface was subsequently regularized in non-feature regions by 12 iterations of normal-direction fairing,

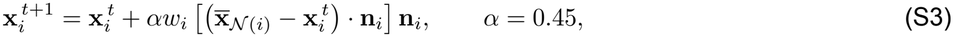

where *w*_*i*_ decreases to zero near protected folds and clefts.

Taubin smoothing ^51^ was then applied to reduce surface irregularities while limiting shrinkage (Fig. S2). Specifically, eight Taubin smoothing iterations with the parameters *λ* = 0.50 and *µ* = −0.53 were applied, with each iteration consisting of alternating smoothing and inflation steps. After smoothing, the mesh was re-voxelized at the low-resolution scale to provide a binary representation for closed-surface cleanup. Narrow tunnel-like voids were identified from voxels that could be filled by a radius-one morphological closing and were bounded by occupied voxels along all three Cartesian directions within four voxels. Only small connected tunnel candidates were filled, and small enclosed cavities disconnected from the exterior were filled separately. The cleaned binary volume was then converted to a signed-distance field, and a new closed triangular surface was reconstructed with marching cubes. The largest connected surface component was retained and decimated using quadric decimation ^53^.

As the above-mentioned low-resolution cleanup and surface re-extraction might introduce small local changes to the exterior geometry, a geometry-correction step was applied after reconstruction. Each vertex of the cleaned mesh was associated with its closest point on the pre-cleanup surface and displaced partway toward that reference position while retaining the cleaned connectivity. The displacement magnitude was bounded relative to the low-resolution voxel spacing, and the correction was reduced locally when it caused excessive compression or expansion of adjacent triangles. Taubin smoothing was further applied after this correction to remove residual faceting. Finally, the mesh was inspected in MeshLab, with any remaining mesh artifacts repaired, yielding a genus-0 closed surface for the subsequent analysis.

The same preprocessing workflow was applied across samples and time points to reduce segmentation and meshing artifacts and provide a consistent basis for comparison.

#### 2.3 Spherical parameterization

The processed gland surfaces were treated as closed genus-0 surfaces. A spherical parameterization was computed using the spherical density-equalizing map (SDEM) method ^44^, with spherical conformal initialization ^54^ or spherical Tutte initialization when needed, followed by Möbius area correction ^55^. Published SDEM parameter values were retained; residual local foldovers were corrected on the sphere without changing the gland-surface coordinates. For the SDEM computation, each triangular face was assigned a density *ρ*_*f*_ = *p*_*f*_ /*A*_*f*_, where *p*_*f*_ is the triangle face area on the original surface and *A*_*f*_ is its area on the sphere. Face densities were interpolated to vertices using area-weighted averages over incident faces. Density diffusion and motion in the direction of decreasing density were iterated subject to the spherical constraint, yielding the mapping *g* : *M →* S^2^ from the gland surface *M* to the unit sphere.

#### 2.4 Harmonic representation and reconstruction

For Ω = (*θ, ϕ*) on the sphere, the three Cartesian components of the inverse mapping **x**(Ω) = *g*^−1^(Ω) were represented using orthonormal spherical harmonics ^45^. With complex basis functions satisfying

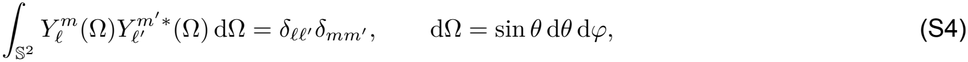

truncation at maximum degree *n* gives

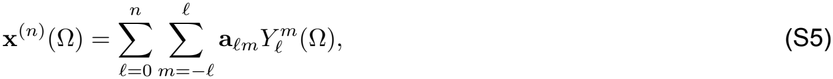

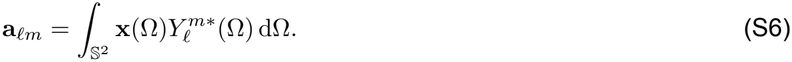

The asterisk denotes complex conjugation. The complex basis for 0 ≤ *m* ≤ *l* is 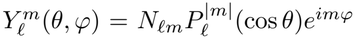, with normalization 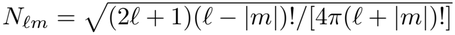. The associated Legendre polynomials are defined, for 0 ≤ *q* ≤ *l*, by

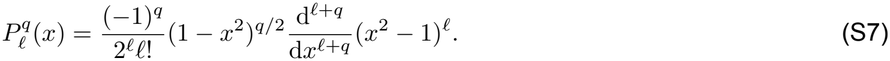

For 1 ≤ *m* ≤ *l*, negative orders are defined by 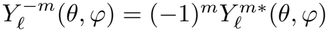.

Each coefficient is a three-component vector describing the *x, y*, and *z* coordinate functions. Reconstructions at different degree cutoffs retain different levels of geometric detail (Fig. S4); a cutoff *n* includes all orders − *l* ≤ *m* ≤ *l* for 0 ≤ *l* ≤ *n*. The eight-dataset comparison (Fig. S3) uses *n* = 20; the degree comparison shows *n* = 5, 10, 20, and 40.

### 3 Numerical implementation of the two-dimensional interface model

The theoretical framework for the minimal interface model is described in Eqs. (2)-(9) in the main text. Here, we provide details of the numerical implementation. Numerical settings and model parameters are collected in Tables S1 and S2. All parameter values are reported in non-dimensional form, using the effective modulus *E*, the cell size *d*, and the line-drag coefficient *ξ* as reference scales. Energies are defined per unit depth perpendicular to the model cross-section, as in the main text. Dimensionless lengths, times, and energies are therefore given by 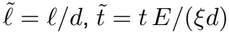, and 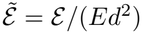. For notational simplicity, tildes are omitted throughout the remainder of this section.

#### 3.1 Initialization

In all simulations, the filament is discretized into *M* edges and *N* = *M* + 1 nodes. The filament length is defined as the sum of all edge lengths between the open ends, 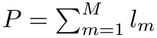, where *l*_*m*_ is the Euclidean distance between the nodes connected by edge *m*. The initial filament length is correspondingly given by 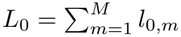. The area *A* is computed using the shoelace formula applied to the corresponding closed contours defined below. The total initial area is denoted by *A*_0_. The initial areas associated with the outer and inner epithelia are defined as *A*_0,out_ = *L*_0_*H* and *A*_0,in_ = *A*_0_ − *A*_0,out_.

##### 3.1.1 Truncated circular geometry

The initial circular geometry is constructed by placing the nodes uniformly along a truncated circular arc of radius *R*_0_ and angular extent *θ*_cut_, centered at the origin (*x, y*) = (0, 0). The angular extent is defined as 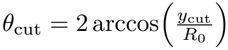, where *y*_cut_ denotes the height at which the circle is truncated. The filament corresponds to the upper portion of the circle. For area computation, the corresponding closed contour is obtained by connecting the two open endpoints with a straight chord.

#### 3.2 Numerical implementation

Node positions are evolved using overdamped Langevin dynamics. At each timestep Δ*t*, deterministic forces are computed from the total energy functional, and unconstrained nodes are updated according to an explicit Euler-Maruyama scheme,

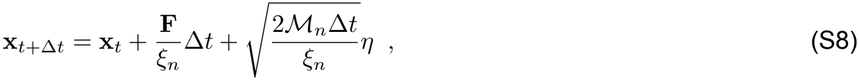

where *η* is a vector of independent standard normal random variables (*η*_*i*_ ~ *N* (0, 1)), representing the discrete-time realization of the Gaussian white-noise process *R*(*t*). Constrained nodes are kept fixed by omitting their updates.

The interaction forces arising from BM stretching resistance, BM bending resistance, epithelial target perimeter and epithelial target area terms (Eqs. (2)-(6) in the main text) are obtained as gradients of the corresponding energy contributions **F** = − ∇*ℰ*, using automatic differentiation as implemented in `JAX` ^56^. Note that at each timestep, the target perimeter and target area change following the exponential growth laws described in the main text (Eqs. (7)-(8)). Steric interaction forces arising from short-range repulsion between nodes and edges are implemented directly and do not derive from an energy functional, following the approach of ^26^. The repulsive interaction acts over the range [0, *l*_0_], with the resulting force decaying smoothly to zero at *l*_0_. To reduce the number of node pair-distance calculations, we use the neighbor-list functionality provided by `JAX-MD` ^57^. For each node, neighboring nodes within a cutoff distance *l*_cutoff_ are tracked. Neighbor lists are rebuilt every *N*_update_ timesteps, so that Δ*t*_update_ = *N*_update_Δ*t*.

Simulations are run until *t*_final_ = Δ*tN*_steps_ = 1.5*τ*_*g*_. Snapshots are saved at intervals of 0.01*τ*_*g*_. Performance is accelerated through just-in-time (JIT) compilation and vectorized operations provided by `JAX`.

##### 3.2.1 Truncated circular geometry

The simulations corresponding to Fig. 3 and Fig. 4 were performed using the parameters listed in Table S1. For Fig. S5A, simulations were performed using the same parameters as in Table S1, while varying *k*_*P*_ over the range [0.001, 0.1] and the BM thickness *h* over the range [0.001, 0.03]. For Fig. 5A, simulations were performed with the same parameters as in Table S1, except that the growth timescale was varied over the range *τ*_*g*_ ∈ [10^3^, 10^7^]. The timestep was set to Δ*t* = 0.0001 for *τ*_*g*_ = 10^3^, Δ*t* = 0.001 for 10^3^ < *τ*_*g*_ ≤ 10^4^, Δ*t* = 0.01 for 10^4^ < *τ*_*g*_ ≤ 10^6^, and Δ*t* = 0.1 for 10^6^ < *τ*_*g*_ ≤ 10^7^. For Fig. S5B the simulations incorporating both perimeter and area growth were performed with *h* = 0.008, *k*_*P*_ = 0.1, and *κ*_*e*_ ∈ {0, 5 × 10^−6^}; all other parameters were identical to those listed in Table S1.

**Table S1.** Baseline parameters for the two-dimensional interface model with a truncated circular initial geometry.

| Parameter class | Symbol | value or value range |
|---|---|---|
| Geometry: | *M* (edges) | 399 |
|  | *N* (nodes) | 400 |
|  | *r*<sub>0</sub> | 5 |
|  | *H* | 1 |
|  | *R*<sub>0</sub> | *r*<sub>0</sub> + *H* |
|  | *y*<sub>cut</sub> | -0.9*R*<sub>0</sub> |
| Growth: | *τ*<sub>*g*</sub> | 1 × 10<sup>6</sup> |
|  | *τ*<sub>*g*,in</sub> | 2*τ*<sub>*g*</sub> |
|  | *τ*<sub>final</sub> | 1.5*τ*<sub>*g*</sub> |
| Elastic and loading terms: | *h* | [0.001, 0.03] |
|  | *k*<sub>*P*</sub> | 0.01 |
|  | *k*<sub>*A*</sub> | 0.1 |
|  | *μ* | *h* = [0.001, 0.03] |
|  | *κ* | $\frac{1}{12}$*h*<sup>3</sup> = [8.3 × 10<sup>-11</sup>, 2.3 × 10<sup>-6</sup>] |
|  | *κ*<sub>*e*</sub> | 5 × 10<sup>-6</sup> |
| Brownian noise and damping: | ℳ | 1 × 10<sup>-7</sup> |
|  | ℳ<sub>*n*</sub> | ℳ*l*<sub>0</sub> |
|  | *ξ* | 1 |
|  | *ξ*<sub>*n*</sub> | *ξl*<sub>0</sub> |
|  | seed definition | secrets.randbits(32) |
| Numerical integration: | Δ*t* | 0.1 if *h* ≥ 0.003, else 0.01 |
|  | cut off length neighbor list | 20*l*<sub>0</sub> |
|  | repulsion range | *l*<sub>0</sub> |
| replicates: | V | 1 or 3 |

##### 3.2.2 Truncated circular geometry -- filament thinning

To mimic the BB-94 washout experiments, the filament is thinned during the simulation. We define an initial BM thickness *h*_start_ and a final thickness *h*_final_. At the washout time point *τ*_washout_, the BM thickness is reduced according to

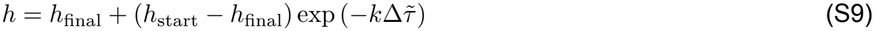

with 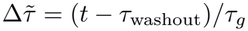, such that *h* = *h*_start_ at *τ*_washout_ and *h → h*_final_ for large times. The parameters related to the washout simulations that were performed for Fig. 5B are listed in Table S2; all other parameters were identical to those listed in Table S1.

**Table S2.**
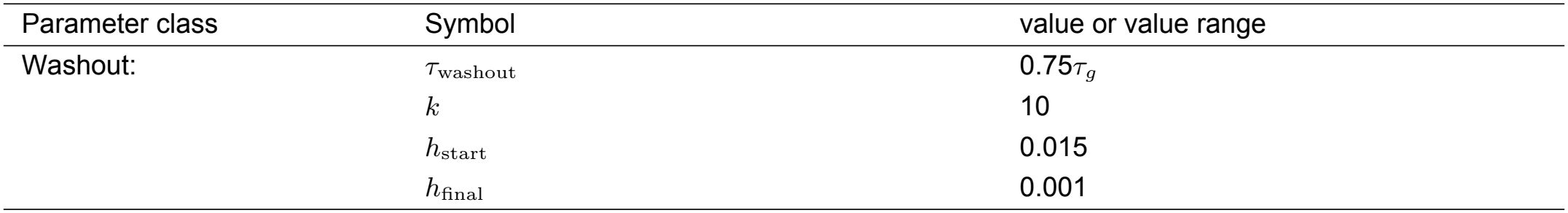
Additional parameters for simulated basement membrane thinning following BB-94 washout.

| Parameter class | Symbol | value or value range |
|---|---|---|
| Washout: | *τ*<sub>washout</sub> | 0.75*τ<sub>g</sub>* |
|  | *k* | 10 |
|  | *h*<sub>start</sub> | 0.015 |
|  | *h*<sub>final</sub> | 0.001 |

##### 3.2.3 Truncated circular geometry -- perimeter growth only

To decouple area growth from perimeter growth for Fig. S5B, we replace Eq. (7) with

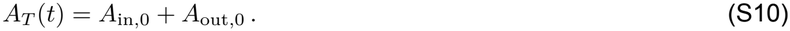

These simulations were performed with *h* = 0.008, *k*_*P*_ = 0.1, and *κ*_*e*_ ∈ {0, 5 × 10^−6^}; all other parameters were identical to those listed in Table S1. We found that bending asymmetry enhances bud asymmetry, but is not strictly required as long as there is a substantial amount of area growth. This suggests that in this model not only the length scale of the buds is controlled by dynamics, but also higher order shape descriptors.

#### 3.3 Numerical accuracy

The total simulation time, *τ*_final_, is chosen to ensure that the slow relaxation modes of interest are captured. Conversely, the timestep Δ*t* is chosen to resolve the fastest relaxation modes. These can be estimated from the characteristic stretching and bending relaxation times of individual filament segments,

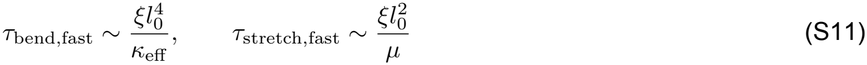

For our geometries, stretching is typically the fastest mode that must be resolved. For the simulations described here, *l*_0_ *≈* 0.1. For BM thicknesses *h* = [0.001, 0.01, 0.1], this yields characteristic stretching relaxation times of *τ*_stretch,fast_ = [10, 1, 0.1]. We therefore typically choose Δ*t* ≤ 0.1 *τ*_stretch,fast_.

In practice, thinner membranes often require smaller timesteps than predicted by these estimates. This reflects the interplay between stochastic fluctuations and nonlinear interactions in the model. For example, large fluctuations can lead to numerical instabilities when coupled to strongly nonlinear forces such as steric repulsion or the area-compressibility term.

#### 3.4 Model analysis and comparison with analytical results

To establish a qualitative comparison of the model results with experiments, we analyzed the shape using the following methods:

##### 3.4.1 Bud detection and mean bud size

For each snapshot, a B-spline was fitted to the filament. The curvature profile was then computed from the spline as the signed angle between consecutive segments divided by the local average segment length. The resulting profile was smoothed with a Gaussian filter, after which clefts were identified as negative curvature peaks using a peak-finding algorithm with a prominence threshold of 1 d^−1^. The number of buds, *N*_buds_, was defined as the number of detected clefts plus one, and the mean bud size was defined as *λ* = *L*_0_/*N*_buds_.

Results are shown in Fig. 4D and Fig. 5A. In addition, this procedure was used to classify simulations into the budding and ballooning regimes as a function of *Eh* and *k*_*P*_ as shown in Fig. S5A. The simulated outcomes (colored dots) broadly follow the theoretical boundary in Eq. (12), with the apparent transition shifted slightly toward higher *k*_*P*_. This shift may arise because shallow clefts near the onset of budding are not always detected by the bud-counting algorithm; approximations in the theory may also contribute.

##### 3.4.2 Fit bud size dependence on *τ*_*g*_

The dependence of normalized bud size on the normalized growth timescale was fitted by nonlinear least squares using the empirical relation

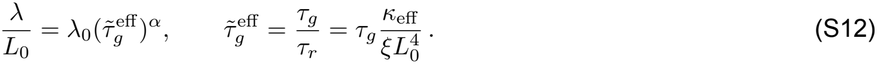

#### 3.5 Details of derivation approximations and scaling laws

##### 3.5.1 Force balance on the membrane

To estimate the perimeter response, we assume homogeneous BM thickness and uniform longitudinal strain, giving a stretching energy *ℰ*_S_ = *Eh*(*P* − *L*_0_)^2^/(2*L*_0_). The equilibrium perimeter, *P*, is obtained by balancing the corresponding stretching resistance against the target-perimeter loading, *F*_S_ + *F*_P_ = 0, where

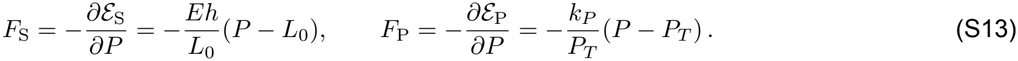

Substituting these expressions into the force balance gives,

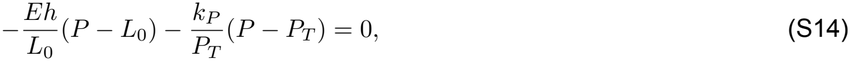

which can be rearranged to obtain

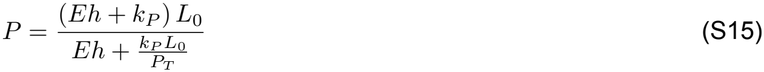

Dividing by *L*_0_ and using that 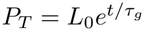

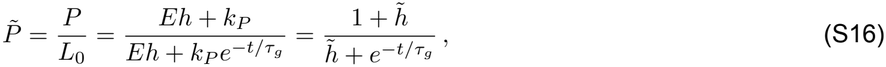

with 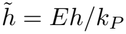.

##### 3.5.2 Acircularity, asphericity, and relative growth

In general, acircularity is defined as 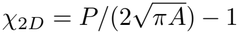, where *P* is the perimeter and *A* the enclosed area, the change relative to the initial configuration is therefore

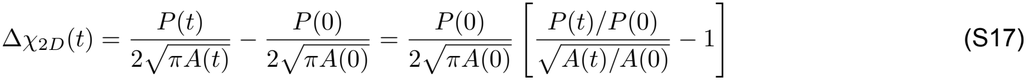

For the minimal interface model, this expression can be simplified using the stretch ratios defined in the main text. We first approximate the perimeter of the enclosed region by the length of the open filament, such that 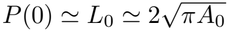, neglecting the small contribution from the closing chord in the circular reference configuration. This gives 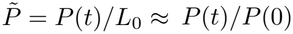. Assuming near-incompressibility further implies *A*(*t*) ≈ *A*_*T*_(*t*) and therefore 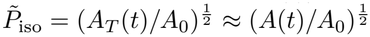. Finally, 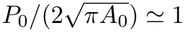, yielding

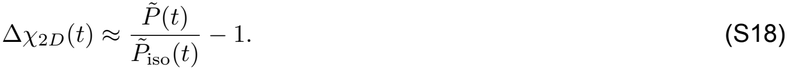

Thus, within the model, acircularity change can be interpreted as the excess perimeter growth relative to that expected from isometric expansion. This approximation is used to aid analytical interpretation. Numerical acircularity is computed directly from the simulated open-filament length and enclosed area.

For the experimental gland surfaces, the definition *χ*_3*D*_ = *S/*[(36*π*)^1/3^*V* ^2/3^] − 1 gives the exact relation

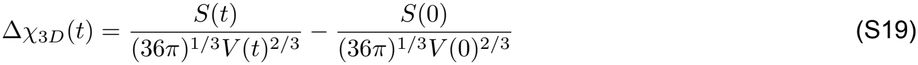

Factoring out the initial geometry yields

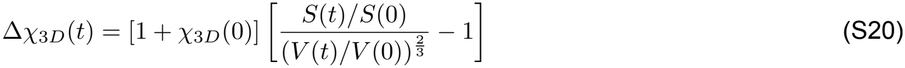

Using the size factors defined in Eq. (1) of the main text, this simplifies to

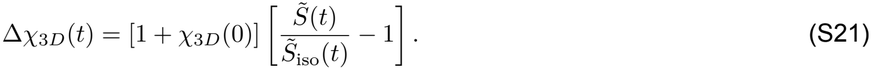

Thus, changes in asphericity quantify excess surface growth relative to isometric growth, with a proportionality factor determined solely by the initial gland shape. No assumption of an initially spherical geometry is required.

##### 3.5.3 Prediction of *h*^*^

At the budding-to-ballooning transition, we expect that 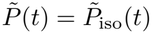. Using Eq. (10) of the main text gives

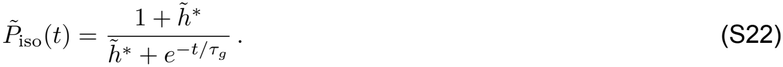

Solving for 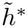 yields

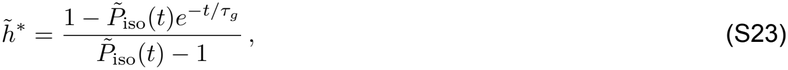

so that 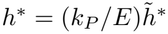. Substituting Eq. (7) into 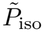, together with the definitions of the initial inner and outer epithelial areas, gives

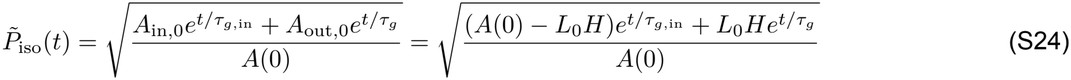

Approximating the initial geometry as circular, so that 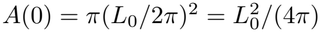, yields

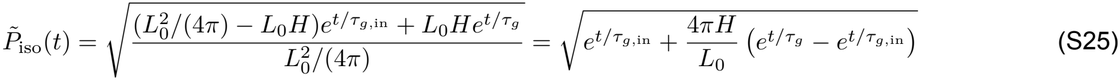

In Eq. (13) in the main text, we set *H* = 1, corresponding to a thickness equal to one cell diameter (*H* = *d* in dimensional units).

##### 3.5.4 Growth rate in the constant thickness model

In the main text we defined

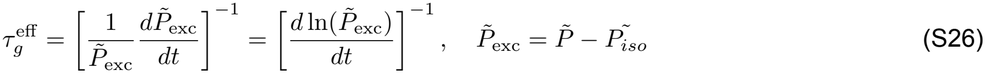

Making use of the approximations to 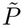 and 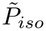 we defined above and provided 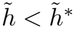, we can write

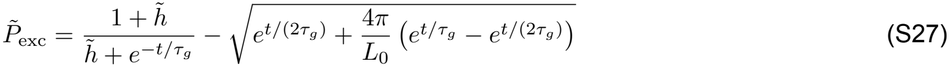

Redefining 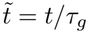, and using *τ*_*g,in*_ = 2*τ*_*g*_, we can write this equation as

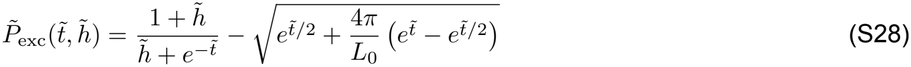

showing that the function 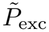 depends on time only through the reduced time 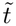. Substituting this expression into the definition of 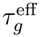 gives

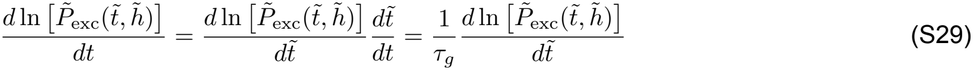

So that

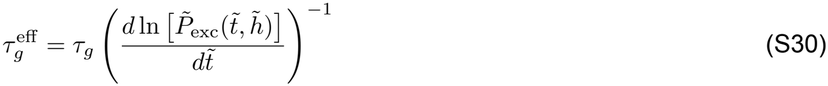

The derivative 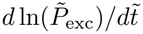 depends only on 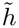 and 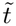, and is therefore independent of *τ*_*g*_. Consequently, for fixed 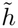 and comparisons over the same reduced window 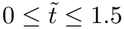, we obtain 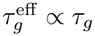.

### 4 Movie legends

**Movie S1. Basement membrane dynamics during control gland budding**. For each of the *xy, yz*, and *xz* views, the left panel shows a midslice through the branching volume and the right panel shows the reconstructed three-dimensional surface in the matching orientation. Volumes were acquired at 5-min intervals.

**Movie S2. Basement membrane dynamics during BB-94 treatment**. For each of the *xy, yz*, and *xz* views, the left panel shows a midslice through the branching volume and the right panel shows the reconstructed three-dimensional surface in the matching orientation. Glands were treated with 5 *µ*M BB-94 for approximately 8 h before imaging began. Volumes were acquired at 5-min intervals.

**Movie S3. Basement membrane dynamics following BB-94 washout**. For each of the *xy, yz*, and *xz* views, the left panel shows a midslice through the branching volume and the right panel shows the reconstructed three-dimensional surface in the matching orientation. Glands were treated with 5 *µ*M BB-94 for approximately 24 h and washed out immediately before imaging, which began within 10 min of the final wash. Volumes were acquired at 5-min intervals.

**Movie S4. Simulated budding under control, inhibition, and washout conditions**. From left to right, simulations represent control, BB-94 treatment, and BB-94 treatment followed by washout. BB-94 treatment and washout are represented by changes in effective membrane thickness. The shared normalized time *t*/*τ*_*g*_ is displayed at the upper left and progresses from 0.00 to 1.50. Filament color indicates curvature on a common scale from −2*d*^−1^ (blue) to 2*d*^−1^ (red), where *d* is the characteristic cell size. Simulation parameters are described in Section 3 and Tables S1 and S2.

**Figure S1.**
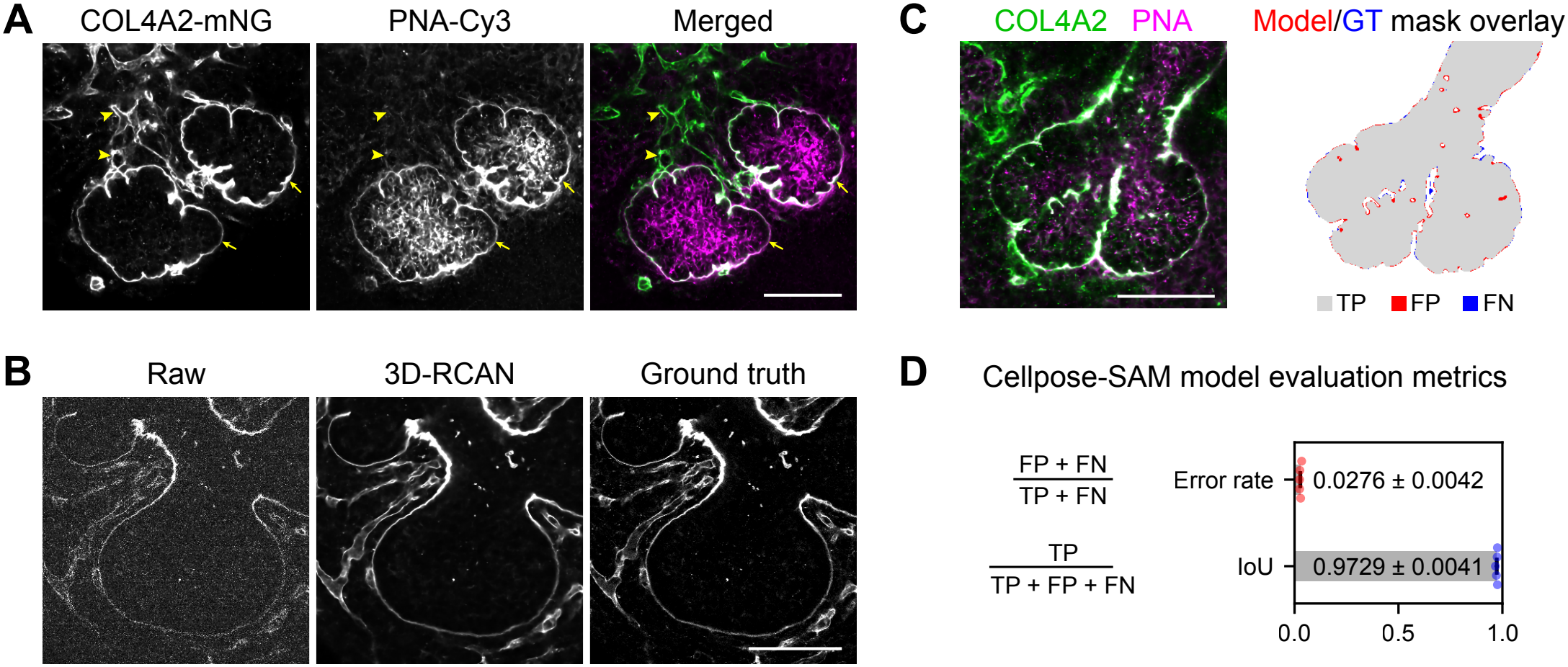
Basement membrane labeling, image restoration, and epithelial segmentation. (**A**) COL4A2-mNG and PNA-Cy3 fluorescence in a developing salivary gland. Arrows indicate the epithelial basement membrane, labeled by both probes; arrowheads indicate COL4A2-mNG-positive structures with little or no corresponding PNA signal. (**B**) Example of a low-SNR COL4A2-mNG image, its 3D-RCAN restoration, and a high-SNR reference image. (**C**) Two-channel fluorescence image and comparison of an epithelial segmentation with the curated reference mask. Gray, true-positive voxels; red, false-positive voxels; blue, false-negative voxels. (**D**) Voxel-wise evaluation of a Cellpose-SAM benchmark model trained on sections from 15 annotated volumes and evaluated on five held-out volumes. Foreground-normalized error is (FP + FN)/(TP + FN) and intersection-over-union (IoU) is TP/(TP + FP + FN). Error was 0.0276 ± 0.0042 (equivalently 2.76 ± 0.42%), and IoU was 0.9729 ± 0.0041 (*n* = 5 held-out volumes). Dots represent individual volumes; bars show means. Error bars indicate SD. Scale bars: 100 *µ*m (A–C).

**Figure S2.**
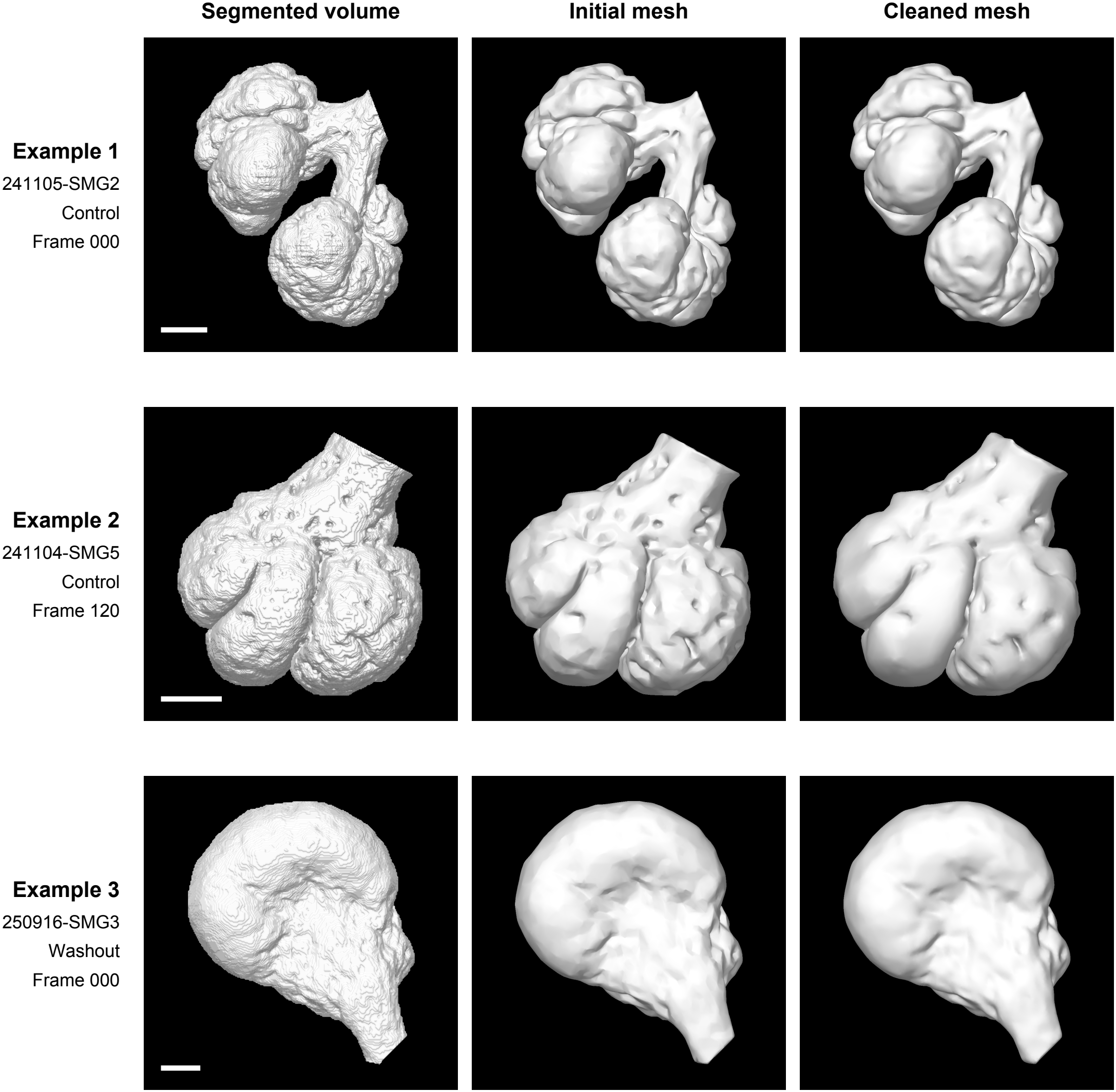
Surface-mesh preprocessing using final datasets. Examples 1–3 are 241105-SMG2 at frame 000, 241104-SMG5 at frame 120, and 250916-SMG3-BB94-washout at frame 000, respectively. Columns show the surface extracted from the clipped binary segmentation (*Segmented volume*), the *Initial mesh*, and the final *Cleaned mesh*. The initial mesh already includes routine smoothing and decimation during mesh construction; the cleaned mesh includes voxelization-based repair and final surface processing (Section 2). Views and physical magnification are matched within each row. Each scale bar applies to its entire row. Scale bars, 50 *µ*m.

**Figure S3.**
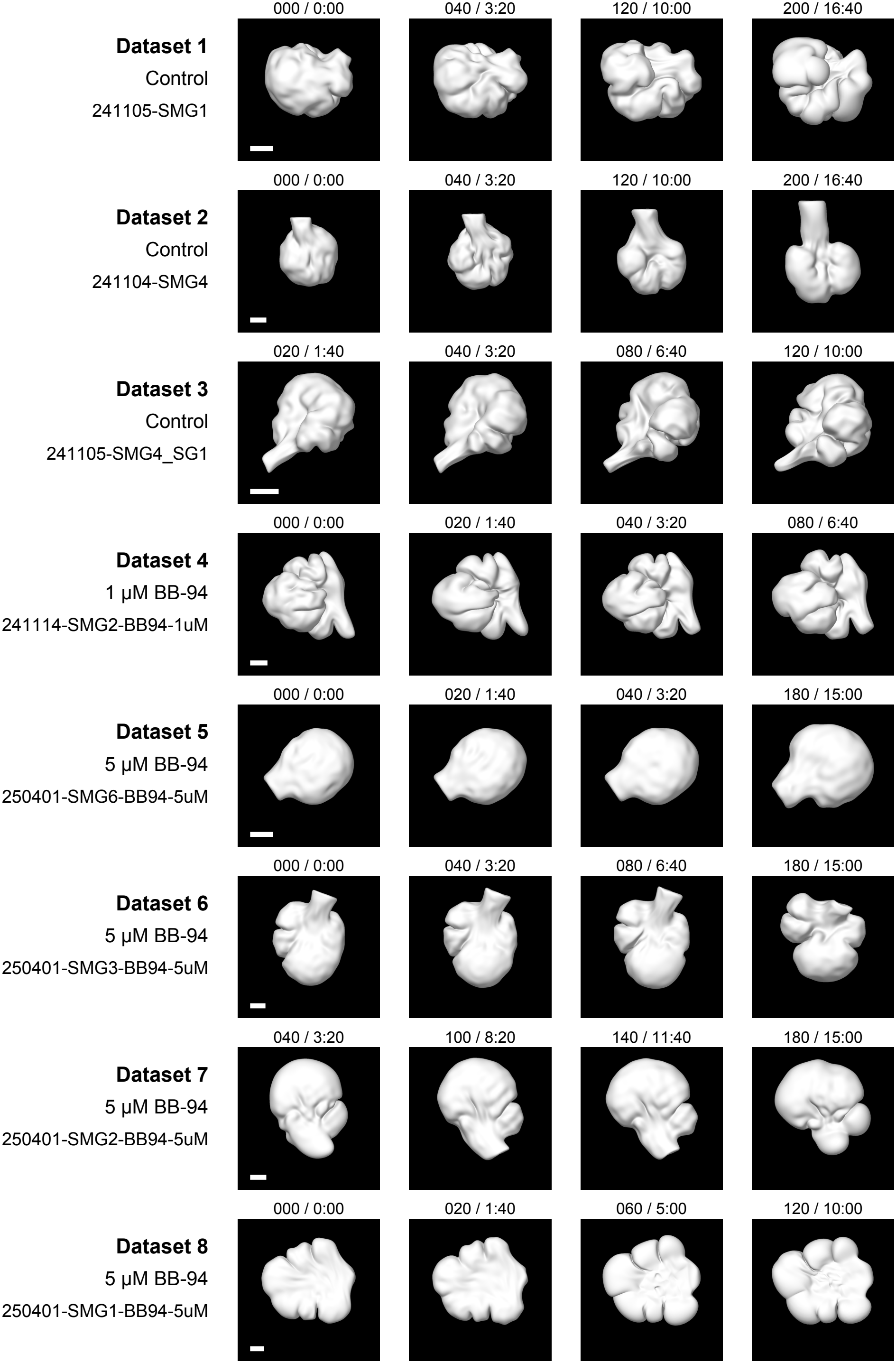
Spherical-harmonic reconstructions from eight final datasets. Reconstructions truncated at maximum degree *n* = 20 are shown at four time points per gland or curated sub-gland. Rows 1–3 are controls, row 4 is a 1 *µ*M BB-94 example, and rows 5–8 are 5 *µ*M BB-94 examples; dataset identities are given at left. These eight examples are distinct from both examples in Fig. S4. Panel labels give the frame index and elapsed imaging time in hours:minutes; acquisition intervals were 5 min, and temporal spacing varies between rows. Orientation and physical magnification are fixed within each row, with translation used to center the gland. Each scale bar applies to its entire row. Scale bars, 50 *µ*m.

**Figure S4.**
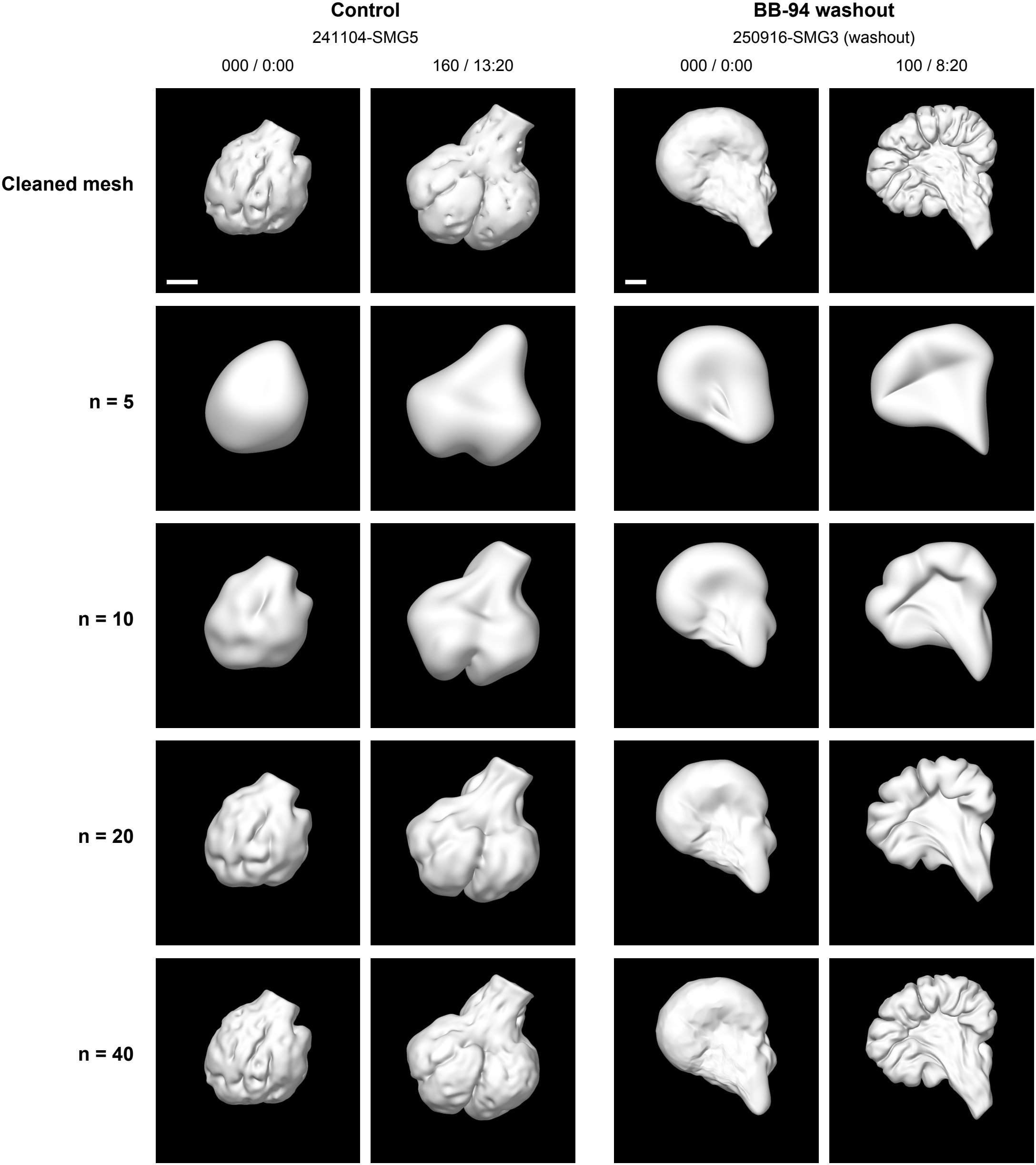
Degree-dependent recovery of final surface detail. The cleaned input mesh and spherical-harmonic reconstructions at maximum degrees *n* = 5, 10, 20, and 40 are shown at two time points for a control gland (241104-SMG5, frames 000 and 160) and a washout sub-gland (250916-SMG3-BB94-washout, frames 000 and 100). These two examples are distinct from all eight glands in Fig. S3. Increasing degree recovers finer surface features. Column labels give the frame index and elapsed imaging time in hours:minutes. Orientation and physical magnification are matched across all panels of each example. Each scale bar applies to all panels of its example. Scale bars, 50 *µ*m.

**Figure S5.**
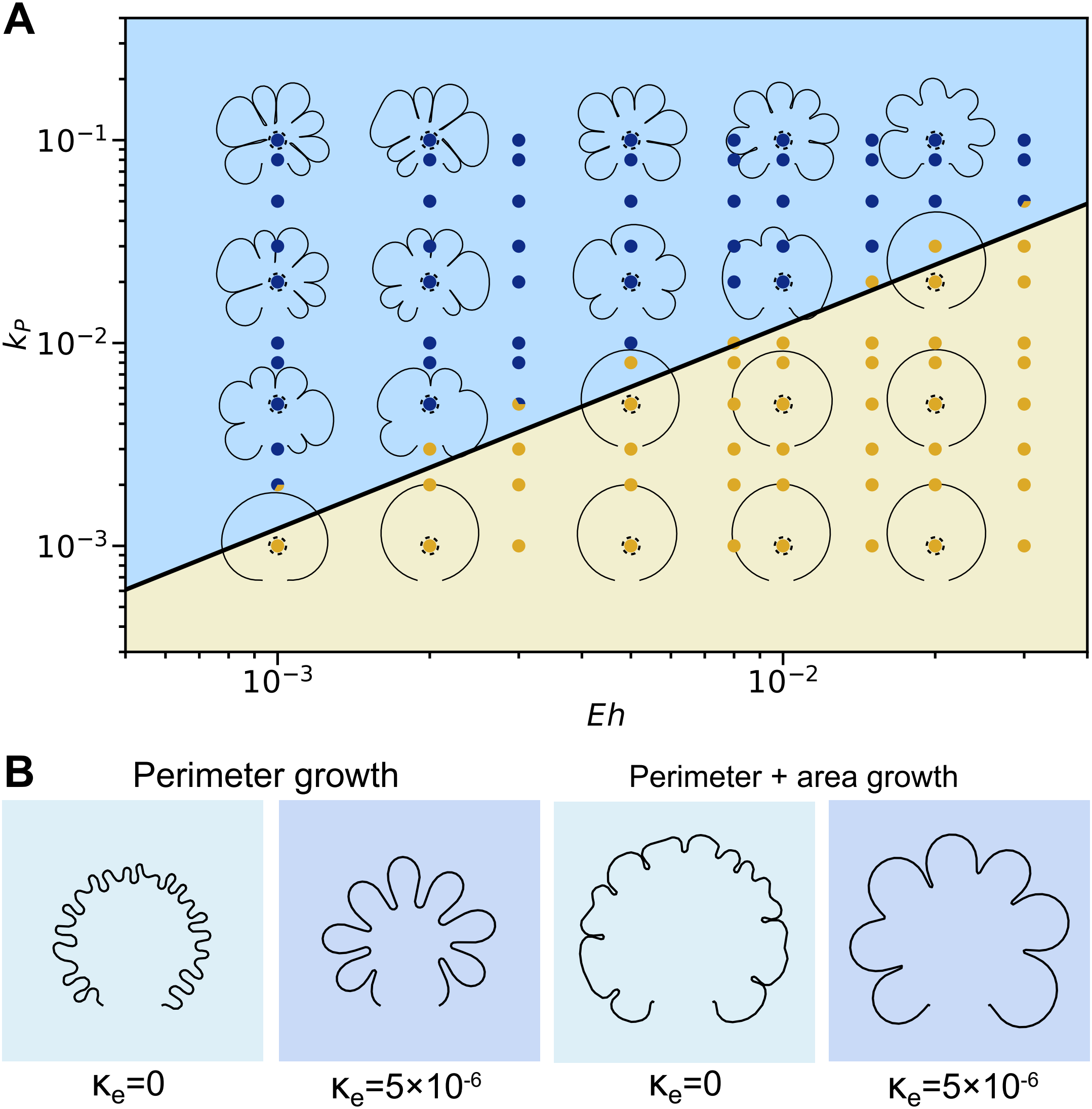
Budding morphospace. (*A*) Morphological phase diagram as a function of *resistivity to stretching* (*Eh*) and *expansivity* (*k*_*P*_) at fixed *L*_0_ and *τ*_*g*_. Each point represents three independent simulations; pie-chart sectors indicate the fraction of simulations exhibiting each morphology. Blue, asymmetric budding; yellow, ballooning. The black line shows the theoretical boundary *h* = *h*^*^ from Eq. (12) evaluated at *t*/*τ*_*g*_ = 1.5. Examples of bud morphology at *t*/*τ*_*g*_ = 1.5 are shown for the data points surrounded by a dashed circle. (*B*) Representative morphologies illustrating the effects of bending asymmetry and target-area growth. Each pair compares *κ*_*e*_ = 0 and 5 × 10^−6^ under perimeter-only growth (left pair) or combined perimeter and target-area growth (right pair). All examples use *t*/*τ*_*g*_ = 1.0, with *k*_*P*_ = 0.1 and *h* = 0.008.

